# Gene flow shapes a multi-locus host plant syndrome in checkerspot butterflies

**DOI:** 10.64898/2026.12.17.774860

**Authors:** Veronika Mrazek, Jana O. Weigel, Christina Panagaki, Prasanna Venkataramanan, Edward Page, Vanda Larsson Åberg, Juan Pablo Cancela, Camille Parmesan, Christopher W. Wheat, Michael C. Singer, Gabriela Montejo-Kovacevich

## Abstract

Adapting to new environments often requires shifts in adaptive syndromes, suites of traits that work only in combination. Theory predicts that gene flow breaks such combinations apart unless their loci sit in non-recombining blocks or selection is strong, but selection is rarely measured in the wild. The butterfly *Euphydryas editha* forms two host-plant ecotypes differing in at least seven traits, with strong field-measured selection against hybrids. Using 151 genomes from nine populations, we identified 36 ecotype-specific selective sweeps, enriched in the *Collinsia*-feeding ecotype for detoxification (P450) and taste-receptor genes. These sweeps are spread across 18 different chromosomes rather than clustered in a few genomic regions. Gene flow, expected to break the syndrome, also helped build it, spreading most selected alleles among populations. Strong selection appears able to maintain a multi-locus syndrome without recombination suppression, which may allow species to adjust it trait by trait as environments change asynchronously.

## Introduction

Human activity is changing environments faster than ever, and many organisms must adapt to new hosts, habitats and climates within a few generations (*1*). Such adaptation rarely involves changing only a single trait. More often, populations must shift a coordinated set of behavioural, physiological, and life-history traits, an adaptive syndrome, as seen in pollination syndromes (*2*), stickleback ecotypes (*3*, *4*), and insect host races (*5*). A syndrome pays off only when its components match. For instance, adult preference for a host is beneficial only if offspring successfully develop on it. Rapid adaptation of syndromes is therefore demanding. The whole trait combination has to be assembled quickly and then held together despite gene flow, because recombination can break apart matching traits, leaving hybrids in a fitness valley (*6–8*). Specialised plant–insect interactions are particularly good systems for studying adaptive syndromes, because host shifts require many traits under strong selection to change together. Yet the genomic basis and architecture of adaptive syndromes remains poorly understood, particularly for syndromes whose fitness consequences have been measured in the field.

A syndrome is only likely to evolve rapidly if the alleles for its traits already exist. When independent populations adapt to the same conditions, they often do so through the same alleles (*9–11*). This convergence can arise from independent mutations at the same loci, but it is predicted to be faster when populations reuse existing alleles (*12*, *13*). Shared alleles under selection can arise in populations by two different routes. One is shared ancestral standing variation, where alleles are present before populations split and later increase in frequency through selection in each. The other is gene flow: alleles arise once and spread among populations. The two routes are often hard to tell apart (*14*). In threespine sticklebacks, freshwater-adapted haplotypes persist at low frequency in the sea, replenished by gene flow from freshwater populations (*15*, *16*), and are reused when a new lake is colonised (*4*, *17*). Both routes allow the traits of a syndrome to be reassembled rapidly and repeatedly, and allele reuse is expected to be highest among closely related populations (*9*, *11*, *18*). However, which routes are used depends on different conditions. Reuse of ancestral standing variation requires that adaptive alleles persist within diverging populations, whereas reuse through gene flow requires migrant exchange among populations (*19*, *20*). Theory predicts that an allele spreads among populations by gene flow more readily when dispersal is high and selection on it is strong (*21*). Distinguishing shared ancestral variation from gene flow therefore requires a mosaic of populations that have repeatedly evolved the same syndrome across their range.

Once assembled, a syndrome must be held together against maladaptive gene flow, because recombination can break up co-adapted combinations of traits. Theory predicts that gene flow between adaptive syndromes favours fewer, larger and more tightly linked loci (*7*), and that inversions capturing several adapted alleles should spread (*6*). Discrete morphs that differ in a few traits within a single population fit this expectation well. The three male mating morphs of the ruff, for example, differ in behaviour, body size and plumage, all controlled by one large non-recombining block (*22*, *23*). Genomic clustering is not the only way to hold a syndrome together, however. When selection on each locus is strong relative to migration, maladapted alleles brought in by gene flow are removed at each locus independently, so the loci need not be linked (*24*). This may explain why multi-trait syndromes and host races that occupy different habitats or hosts can involve multiple unlinked loci, sometimes alongside a few inversions, as in marine–freshwater sticklebacks (*4*). Non-recombining blocks also carry costs. A block must first capture the right combination of adaptive alleles, and without recombination it cannot purge the deleterious mutations it accumulates (*25*). Whether a syndrome persists with or without clustering should therefore depend on how strongly selection acts against intermediate and mismatched phenotypes, which is rarely measured in the wild.

Edith’s checkerspot butterfly, *Euphydryas editha*, is one of the few species in which selection on a multi-trait syndrome has been measured in the wild. Across western North America, this highly sedentary species (*26*, *27*) forms discrete local populations, most of which specialise on individual host plants in the families Plantaginaceae and Orobanchaceae (*28*). Three independent bouts of rapid host-use evolution have been documented in this species, each taking fewer than 30 generations (*29*). This potential for rapid evolution, together with being the first species documented to shift its range in an apparent response to global warming (*30*), has made *E. editha* a model for studying adaptation to environmental change.

To understand how adaptive syndromes arise and are maintained in the wild, we need a syndrome that has a genetic basis, is under strong ecological selection, and has evolved repeatedly. The host plant-feeding ecotypes of *E. editha* in the western Sierra Nevada of California meet all three conditions. These populations are adapted to either of two host plant genera, but never to both, even when both hosts grow in sympatry (*29*, *31*). Populations adapted to *Collinsia* (Plantaginaceae) are monophagous, while those adapted to *Pedicularis* may also use *Castilleja* species (both Orobanchaceae). The butterfly ecotypes differ in at least seven heritable traits spanning female preference and response to host visual and chemical stimuli, oviposition behaviour, clutch size, larval and adult geotaxis, and larval performance (*28*) (Fig. 1A; Table S1), more than in most insect host races studied, and hybrids are intermediate in many of these traits. Field experiments show that such intermediate traits reduce larval growth by 15–50% and early survival by up to 70%, placing hybrids in a deep fitness valley between the parental peaks (*8*), and selection on female preference is stabilising in both ecotypes (*31*). Finally, the two butterfly ecotypes are interspersed across the landscape and each ecotype uses two host plant species belonging to the same genus. This allows the same syndrome to be compared across diverse population pairs, separating repeated host-associated differentiation from the history of any single population. Yet despite decades of ecological and experimental work on these ecotypes, the genomic basis of the syndrome remains unknown.

**Figure 1.**
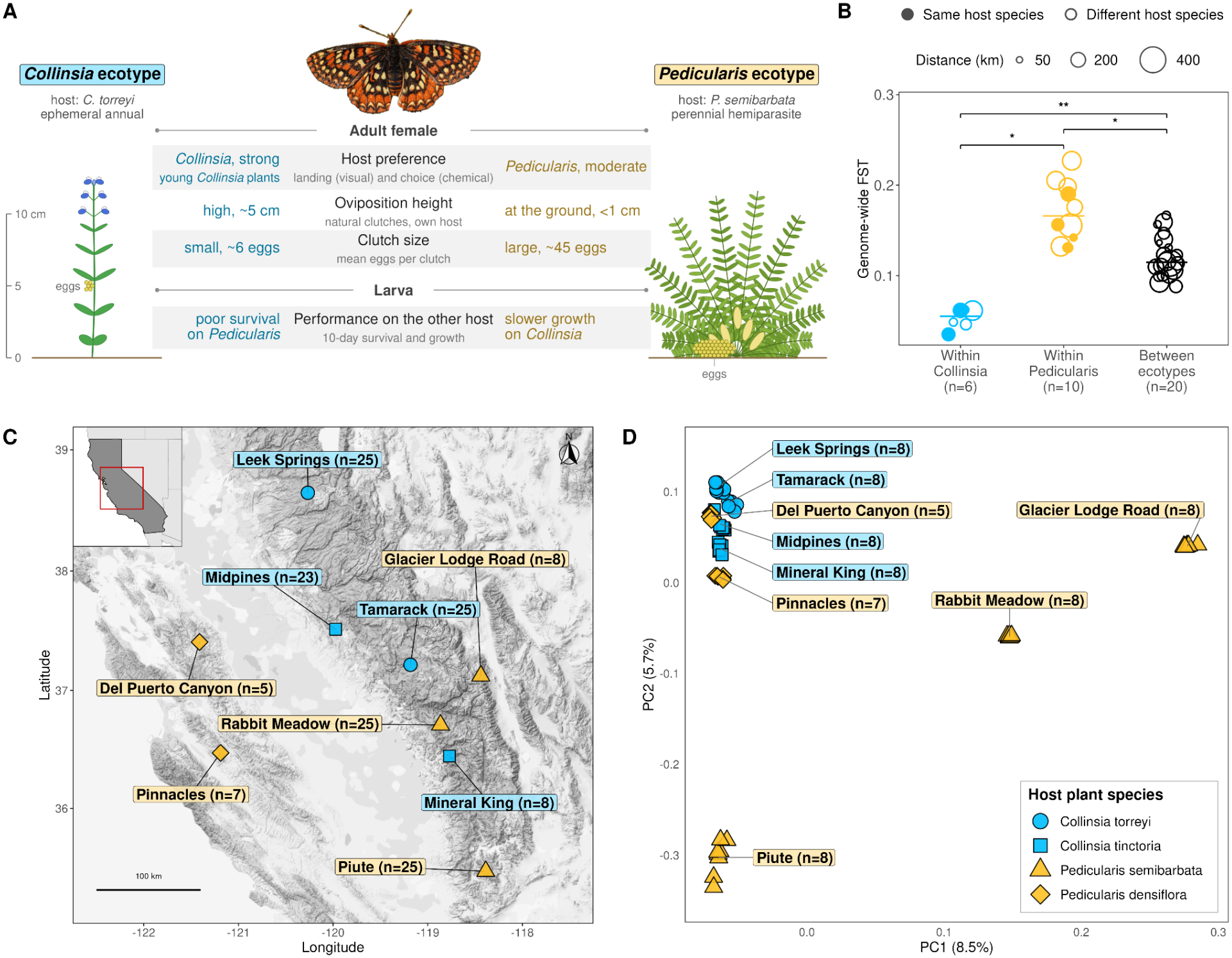
*E. editha* ecotypes, distribution and genome-wide differentiation patterns. (A) Syndrome traits that differ between *Collinsia*- and *Pedicularis*-adapted ecotypes, with the typical state in each ecotype as measured in the literature for one species per genus, *Collinsia torreyi* and *Pedicularis semibarbata* (*8*, *28*). B) Genome-wide pairwise Fst between populations, grouped by comparison type: within the *Collinsia* ecotype (n = 6 pairs, blue), within the *Pedicularis* ecotype (n = 10, gold) and between ecotypes (n = 20, black). Each point is one population pair; filled points are pairs feeding on the same host-plant species within each genus and open points pairs on different species. Genome-wide Fst is the mean of per-window Fst (50 kb windows, 10 kb step) weighted by the number of sites per window, excluding the Z chromosome. Horizontal bars show group medians. Differences in median Fst between groups were tested by permuting ecotype labels among populations (9,999 permutations, two-tailed): * p < 0.05, ** p < 0.01. (C) Mean sampling coordinates per population, coloured by ecotype and shaped by host species, with sample sizes in the labels. (D) A genotype-likelihood covariance matrix from PCAngsd for 68 individuals (≤ 8 per population). Individuals are coloured by ecotype and shaped by host species.

Here, we use these replicated ecotypes to identify the genomic regions associated with host adaptation in *E. editha* to assess their genomic architecture, how they arose and are maintained. We sequenced 151 genomes, from nine Californian populations of both ecotypes. These included the four populations in which the syndrome and the fitness costs of ecotype hybridisation were measured in the field (Leek Springs, Tamarack, Rabbit Meadow and Piute) (*8*). We identified regions repeatedly differentiated between ecotypes and the ecotype-specific sweeps within them, and asked two questions. Are the sweeps clustered in a few large blocks or spread across chromosomes? and, were the selected alleles shared among populations via gene flow or from ancestral standing variation? We find that each ecotype’s sweeps lie on 12 different chromosomes and that selected alleles were shared among populations mainly via gene flow. A multi-trait syndrome under strong selection can therefore persist without genomic clustering, assembled largely from alleles exchanged among populations.

## Results

### Host ecotypes are not consistently separated genome-wide

Our final dataset consisted of 151 whole genomes from nine *E. editha* populations: four *Collinsia*-feeding populations (two on *C. torreyi* and two on *C. tinctoria*) and five *Pedicularis*-feeding populations (three on *P. semibarbata* and two on *P. densiflora*), distributed across the *E. editha* species range (Fig. 1A; Data S1). The two ecotypes differ in a suite of larval and adult-female traits, including larval performance, foraging height, female preference between and within host species, oviposition height and clutch size (Fig. 1A) (*8*, *8*). *Collinsia*-feeding and *Pedicularis*-feeding populations are interspersed geographically (Fig. 1C), which allowed us to ask whether genome-wide genetic variation is structured by geography or by host ecotype.

We grouped the 36 population pairs into three types: comparisons within *Collinsia* ecotypes (n = 6), within *Pedicularis* ecotypes (n = 10) and between ecotypes (n = 20). Genome-wide Fst was very low among *Collinsia*-feeding populations (median 0.055, range 0.035–0.062, n = 6 pairs), even when 278 km apart (Leek Springs and Mineral King, Fst = 0.061, Fig. 1B). *Pedicularis*-feeding populations were more differentiated from each other (median 0.166, range 0.131–0.227, n = 10) than from *Collinsia*-feeding populations (median 0.115, range 0.088–0.167, n = 20; Fig. 1B). Median Fst within *Collinsia*, within *Pedicularis* and between ecotypes all differed from each other in permutation tests that shuffled ecotype labels among populations (p = 0.008–0.048). Geographic proximity therefore does not ensure genetic similarity: Mineral King and Rabbit Meadow populations, 31 km apart and using on different hosts, were more differentiated (Fst = 0.137) than any two *Collinsia*-feeding populations, and sharing a host species did not reduce differentiation among *P. semibarbata*-feeding populations (Fst = 0.142–0.190). Median absolute divergence (dXY) barely differed among the three comparison types (0.0234–0.0244; Fig. S1C), whereas nucleotide diversity was lowest in the three *P. semibarbata*-feeding populations (π = 0.0160–0.0181; Fig. S1A). Their higher Fst therefore largely reflects lower diversity within populations, not deeper divergence between them.

A balanced PCA of individuals (Fig. 1D) showed the same pattern. All four *Collinsia*-feeding populations formed a single tight cluster together with the two *P. densiflora*-feeding populations (Del Puerto Canyon and Pinnacles), whereas each of the three *P. semibarbata*-feeding populations was distinct: PC1 (8.5% of variation) set Glacier Lodge Road and Rabbit Meadow apart, and PC2 (5.7%) set Piute apart. Genome-wide differentiation therefore follows neither geography nor ecotype alone: *Collinsia*-feeding populations are weakly differentiated across the Sierra Nevada, whereas *P. semibarbata*-feeding populations are strongly differentiated from each other. Against this weak genome-wide background, regions that are repeatedly differentiated between ecotypes should stand out, making them candidates for the genetic basis of the host-plant syndrome.

### Host-associated differentiation is concentrated in 5% of the genome

To identify the genomic regions potentially underlying host-plant adaptation, we first searched for genomic windows strongly differentiated between ecotypes. Our sampling of four *Collinsia*-feeding and five *Pedicularis*-feeding populations gives 20 between-ecotype population pairs, each a separate comparison of the two ecotypes. Regions that are repeatedly differentiated across many of these pairs, involving independent populations, are unlikely to reflect the demographic history of any single population. Within each of the 20 between-ecotype comparisons, we standardized window Fst to zFst so that pairwise population comparisons with different baseline differentiation could be contrasted. We then identified shared highly differentiated regions (SHDRs hereafter): regions where outlier windows (zFst > 4) overlapped across comparisons involving at least two *Collinsia*-feeding and at least two *Pedicularis*-feeding populations. Because each population contributes to four or five between-ecotype comparisons, a single unusually divergent population could produce outlier windows in all of its comparisons. Such a region would appear repeated, even though it reflects the history of only one population. By requiring two populations of each ecotype ensures that every SHDR is supported by at least two between-ecotype comparisons that share no population (Fig. 2C), which avoids pseudo-replication.

**Figure 2.**
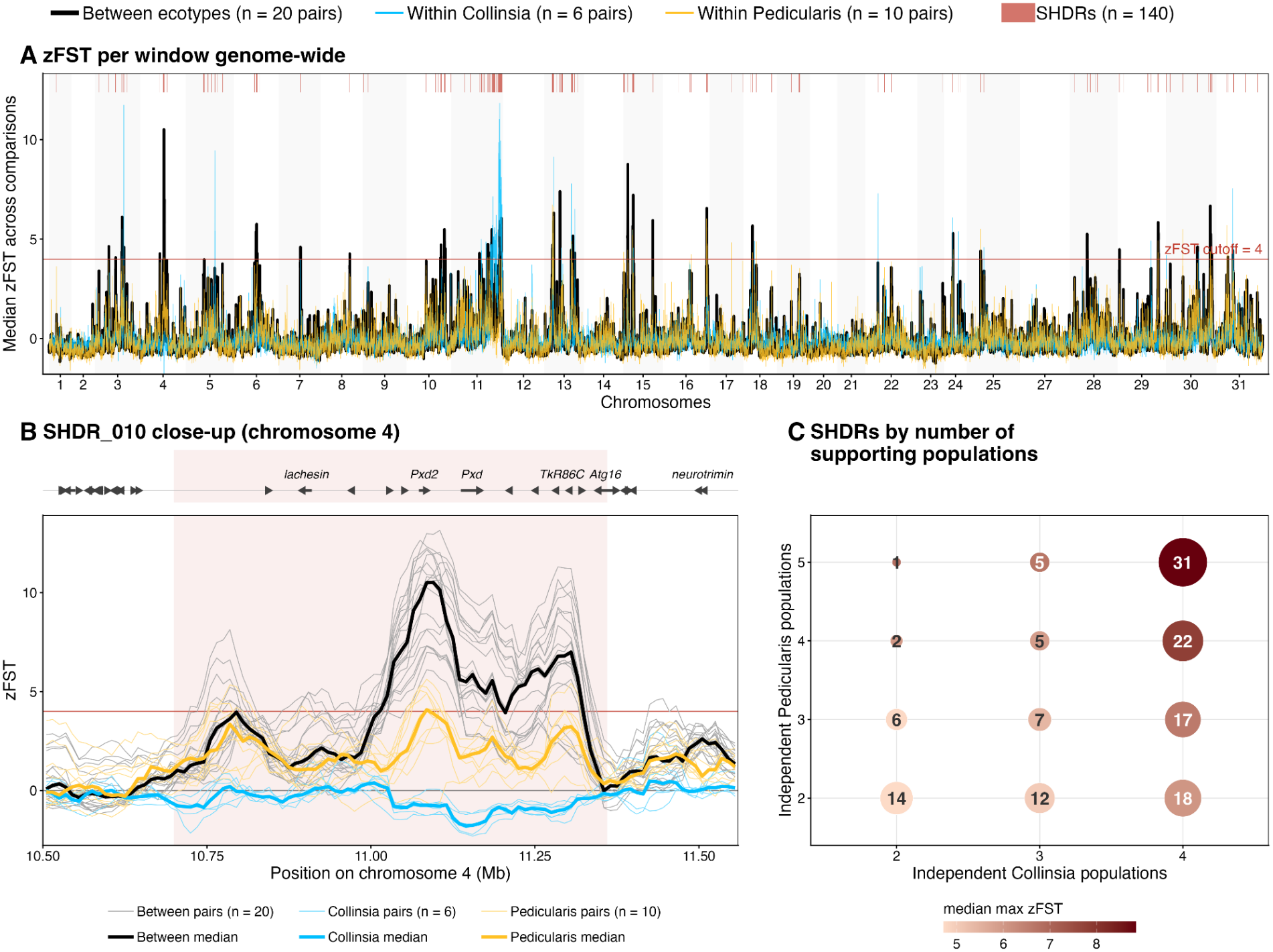
Genomic regions repeatedly differentiated between *Collinsia*- and *Pedicularis*-adapted ecotypes of *Euphydryas editha*. (A) Genome-wide differentiation between populations in 50-kb windows (10-kb steps), shown as zFst (Fst standardised within each pairwise population comparison) and summarised as the median across comparisons. The thick black line is the median across the 20 between-ecotype population pairs, and the thin lines are the medians across the within-ecotype pairs of *Collinsia* (blue; 6 pairs) and *Pedicularis* (yellow; 10 pairs) populations. Red ticks along the top mark the 140 shared highly differentiated regions (SHDRs), and the red line marks the outlier cutoff (zFst = 4), which was applied to each comparison separately when calling SHDRs. Alternate chromosomes are shaded; the Z chromosome (scaffold 26) is excluded. (B) Close-up of SHDR_010 on chromosome 4 (pale red; 10.70–11.36 Mb) with 200 kb on either side, showing zFst for every pair as thin lines (coloured by comparison type) with the median for each ecotype as thick lines. Arrows above show gene models in the direction of transcription, labelled with the annotated genes *lachesin*, *Pxd2* (a partial *Pxd*-like gene model), *Pxd*, *TkR86C*, *Atg16* and *neurotrimin*; the red line marks the outlier cutoff as in (A). (C) Number of SHDRs (bubble size and label) by the number of *Collinsia* and *Pedicularis* populations involved in their outlier between-ecotype comparisons. Colour shows the median, across the SHDRs in each cell, of each SHDR’s maximum zFst. By definition, every SHDR involves at least two populations of each ecotype.

The 12,326 outlier windows revealed 1,862 merged outlier intervals and 299 candidate regions, of which 140 were outliers in at least two populations of each ecotype and were retained as SHDRs. Of the 159 non-SHDR regions, 86 were outliers in only a single comparison and 73 were driven by a single population, most often a single *Pedicularis*-feeding population (56 regions; e.g. Piute in 16 and Glacier Lodge Road in 14). The 140 SHDRs covered 28.15 Mb, or 4.9% of autosomal windows, with a median length of 145 kb (range 50–1,100 kb), and were spread across 24 of the 30 autosomes. This small fraction of ecotype associated regions explains why an earlier study with microsatellite and AFLP markers found no host-associated differentiation in *E. editha* (*31*).

Differentiation between ecotypes was concentrated in SHDR regions (median between-ecotype zFst 2.32 in SHDR windows, against −0.27 elsewhere), and most SHDRs were supported by many more comparisons than the two-comparison minimum (median 8 of 20). Support was most consistent on the *Collinsia* side: 88 SHDRs (63%) involved all four *Collinsia*-feeding populations, consistent with their low genome-wide differentiation. There were 31 SHDRs (22%) involved in all nine populations (Fig. 2C), and they exhibited the highest peak differentiation (median maximum zFst 6.5, range 4.2-14.0; Fig. 2C; Data S2). SHDRs were also mildly differentiated within ecotypes, but less than between them (median excess 0.45; Fig. 2B), and more among *Pedicularis*-feeding pairs (median zFst 1.89, mainly *P. semibarbata* against *P. densiflora* feeders) than among *Collinsia*-feeding pairs (1.01). The SHDRs are thus a common set of regions repeatedly differentiated between *Pedicularis*-feeding and *Collinsia*-feeding ecotypes, across most population pairs and across host species within each ecotype.

A local PCA across the genome, which uses no population or host labels, identified the same regions as outliers. Of the 140 SHDRs, 106 (76%) overlapped at least one of 522 local PCA outlier windows (out of 17,349 windows of 5,000 SNPs). By comparison, only 20% of SHDRs (95% range 14–26%) overlapped an outlier window when they were placed at random on their own scaffolds (Fig. S2A, B). The SHDRs are therefore among the most differentiated regions of the genome whether or not population and host labels are used. Outside SHDRs, the *P. densiflora*-feeding populations clustered with the *Collinsia*-feeding populations, as in the genome-wide PCA (Fig. 1D). Within SHDRs, however, *P. densiflora*-feeding populations grouped with the other *Pedicularis*-feeding populations, and the share of variation among population means explained by host ecotype rose from 16% to 34% (Fig. S2C, D). Thus, the *P. densiflora*-feeding populations resemble other *Pedicularis*-feeding populations at SHDRs, despite a genomic background closer to that of *Collinsia*-feeding populations.

### Ecotype-specific sweeps are spread across 18 chromosomes

SHDRs show where the ecotypes are differentiated, but not why. Differentiation can build up without host-associated selection, for example through background selection or sweeps of alleles favoured in both ecotypes, as well as through positive selection in one ecotype. These processes leave distinct signatures in within-population diversity and between-population divergence. To distinguish between them, we compared nucleotide diversity (π), Tajima’s D and absolute divergence (dXY) inside each SHDR with same-sized blocks across the entire genome in the same population, and assigned each SHDR to one of five classes: a sweep in one ecotype, maintained divergent haplotypes, a diversity peak, reduced diversity in both ecotypes, or unclassified (Fig. 3A, Data S2). A signal was counted for an ecotype only when it was present in at least two of its populations, because a sweep in a single population could reflect that population’s own history.

**Figure 3.**
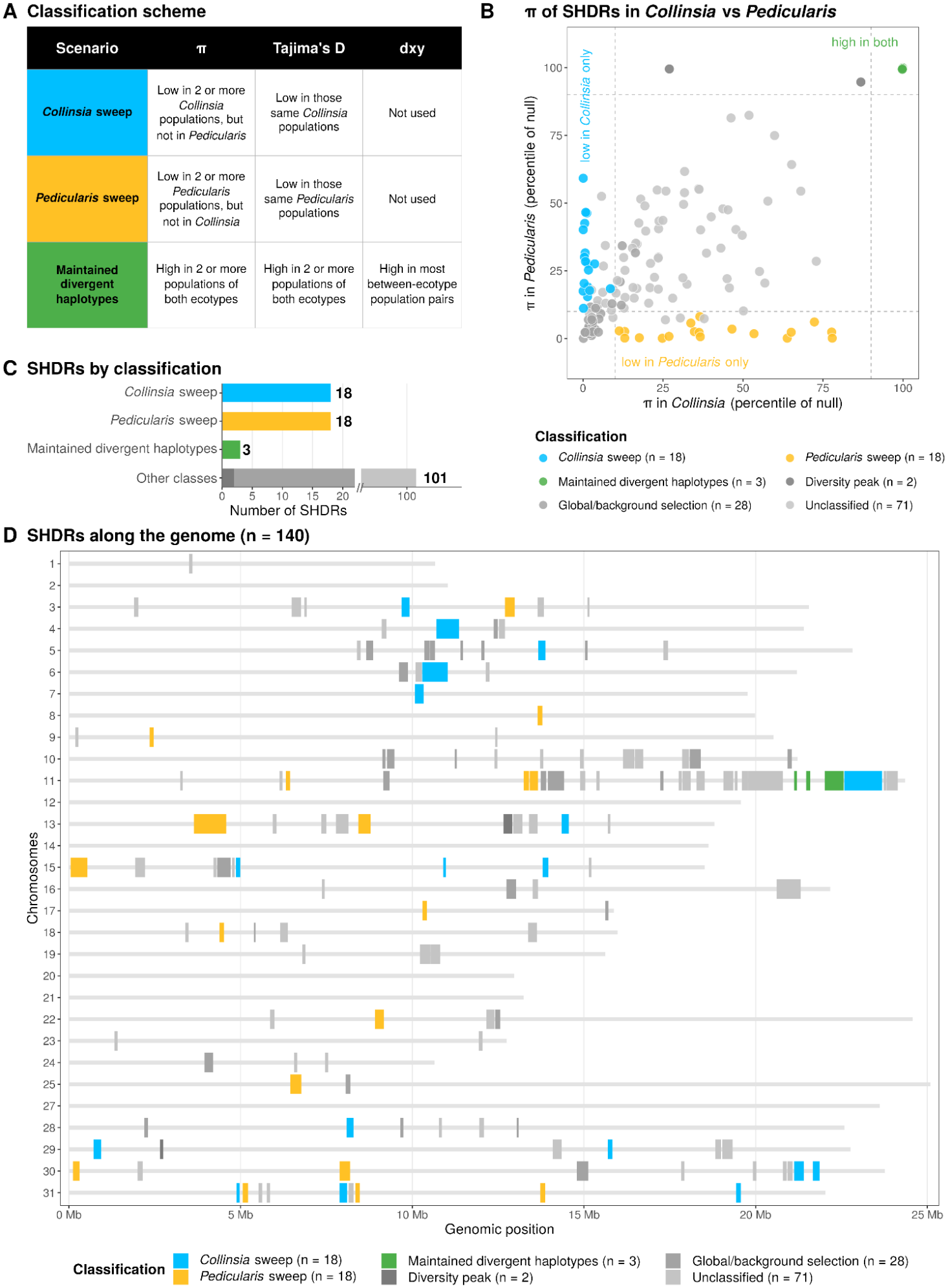
Shared highly differentiated regions combined with selection statistics reveal ecotype-specific selective sweeps. (A) Rules for the three focal classes (both ecotype sweep classes and maintained divergent haplotypes); the other classes are described in the text. (B) Each point is one SHDR, plotted at its π percentile in *Collinsia* (x) and *Pedicularis* (y). Values per ecotype: sweeps, lowest minimum-π percentile of the swept populations (median across populations for the other ecotype); diversity peaks and maintained divergent haplotypes, highest maximum-π percentile of the high-π populations (median if fewer than two); other classes, median mean-π percentile. Dashed lines mark the 10th and 90th percentiles. C) Counts of SHDRs per class; diversity peak (2), global/background selection (28) and unclassified (71) are stacked as “Other classes” (101). The count axis is broken between 22 and 95. (D) Each SHDR is drawn at its true position and extent on its chromosome, coloured by class (Chr 1 at top).

Of the 140 SHDRs, 36 (26%) carried a sweep signature in one ecotype: 18 in *Collinsia*-feeding populations and 18 in *Pedicularis*-feeding populations (Fig. 3C, Table S2). In these regions, both π and Tajima’s D fell below the 10th percentile of same-sized regions across the genome in at least two populations of one ecotype, while π was reduced in at most one population of the other ecotype. Sweeps in the two ecotypes were therefore largely separate in π space (Fig. 3B). *Collinsia* sweeps had low π in *Collinsia*-feeding populations but not in *Pedicularis*-feeding populations, and *Pedicularis* sweeps showed the reverse pattern. Sweep SHDRs had a median length of 210 kb in *Collinsia* (range 80–1100 kb) and 175 kb in *Pedicularis* (range 120–940 kb). The sweeps of each ecotype lay on 12 different chromosomes, with at most three on any one chromosome, and together the 36 sweeps lay on 18 of the 30 autosomes. Within an ecotype, only two SHDRs lay within 1 Mb of each other (SHDR_046/047 and SHDR_130/131; Fig. 3D). Only one sweep, SHDR_063, lay within a candidate inversion on chromosome 11. In neither ecotype were the sweeps clustered in a single non-recombining block.

The two ecotypes differed in how widely their sweeps were shared across populations and host species. *Collinsia* sweeps were often shared across both host species within the Collinsia genus: ten of the 18 sweep SHDRs were found in populations feeding on both *C. torreyi* and *C. tinctoria*, seven only in *C. torreyi*-feeding populations, and one only in *C. tinctoria*-feeding populations, and eight *Collinsia* sweeps were detected in three or all four *Collinsia*-feeding populations. In contrast, among *Pedicularis*-feeding populations, 16 of the 18 *Pedicularis* sweeps were detected only in those feeding on *P. semibarbata*. Rabbit Meadow carried all 18, Glacier Lodge Road 14, and Piute six, whereas only Pinnacles among the *P. densiflora*-feeding populations carried two sweeps (Table S2). This is unlikely to reflect their small sample sizes (5 and 7 individuals): Glacier Lodge Road, with 8, carried 14 sweeps, and Tajima’s D varied across the genome as much in these populations as in the larger ones (Fig. S1B). In a merged local PCA of the *Collinsia*-sweep SHDR regions, individuals from all four *Collinsia*-feeding populations formed a single cluster, and host ecotype explained 40% of the variation among populations (Fig. S2E). At *Pedicularis* sweeps, Rabbit Meadow and Glacier Lodge Road separated most strongly from all other populations, and the *P. densiflora*-feeding populations moved slightly away from the *Collinsia* cluster; host ecotype explained 28% of the variation, more than outside SHDRs (16%) but less than at *Collinsia* sweeps (Fig. S2F). Sweeps in the *Collinsia* ecotype are thus shared across host species, whereas those detected in the *Pedicularis* ecotype mainly reflect selection in *P. semibarbata*-feeding populations.

Most other SHDRs showed no ecotype-specific diversity signature. Twenty-eight (20%) had reduced π in both ecotypes without high dXY, consistent with background selection or sweeps of alleles favoured in both ecotypes, which raise Fst by reducing within-population diversity (*32*, *33*). Seventy-one (51%) were strongly differentiated but passed none of our diversity thresholds; these may include soft or partial sweeps and regions differentiated by drift. Two had high π in at least two *Pedicularis*-feeding populations and met no other rule (diversity peaks). The remaining three, adjacent on chromosome 11 (SHDR_060–062; 20.95–22.70 Mb; Fig. 3D, Fig. S3), had high π and high Tajima’s D in at least two populations of both ecotypes and high dXY in more than half of the between-ecotype pairs, as expected under long-term balancing selection or a structural variant (maintained divergent haplotypes). These SHDRs lie within a candidate inversion detected by local PCA (∼17.79–23.87 Mb; Fig. S4A). However, the inversion does not separate the ecotypes. The alternative arrangement was found only in populations feeding on *C. tinctoria* (Fig. S4B–D) and π was high in the *Pedicularis*-feeding and *C. tinctoria*-feeding populations but only locally in the *C. torreyi*-feeding populations (Leek Springs at SHDR_062; Fig. S3B). It also contains just one of the 36 sweeps (SHDR_063). The 36 sweeps are therefore the only SHDRs with a signature of selection specific to one ecotype and we focus our further analyses on them.

### Selected alleles were shared among populations mainly via gene flow

How populations come to share a selected allele may be affected by their evolutionary history (*9*, *17*), so we first describe their genome-wide relationships. In the TreeMix tree without migration, the four *Collinsia* populations formed one monophyletic group closest to the *P. densiflora* populations (98%; Fig. 4A). In NGSadmix at K = 4, the highest K that converged, the four *Collinsia* populations shared one cluster, whereas the *Pedicularis* populations fell into three (Fig. 4A; Fig. S5A). No individual had the intermediate ancestry of a recent hybrid or migrant, but both *C. tinctoria* populations carried ancestry from clusters of *Pedicularis*-feeding populations, mainly *P. densiflora* (median 0.30 in Mineral King and 0.19 in Midpines).

**Fig. 4.**
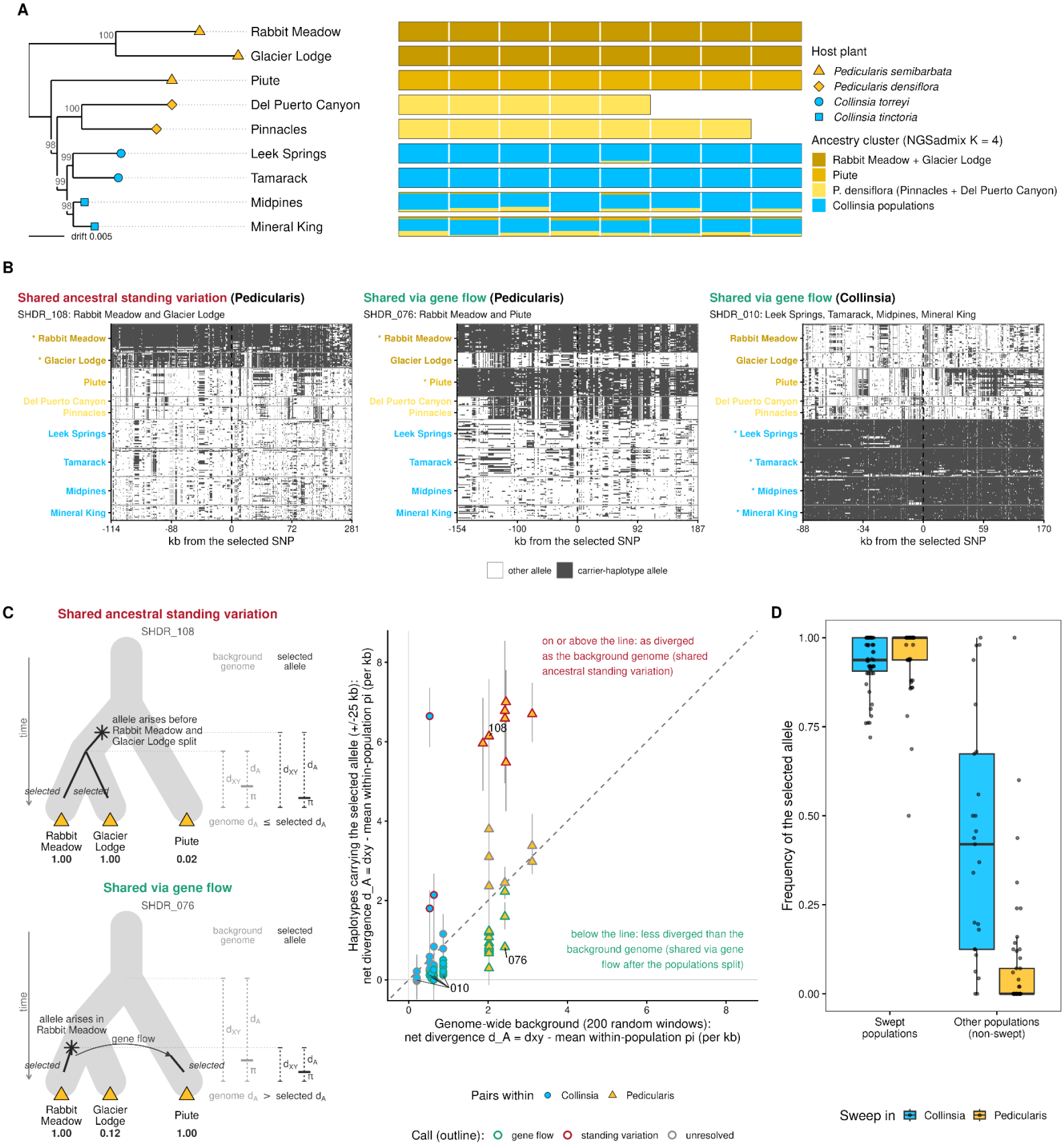
How the repeated ecotype sweeps spread between populations. (A) TreeMix population tree (no migration; node labels, bootstrap support in %) and NGSadmix ancestry proportions (K = 4) of each individual; symbols show host species as in Fig. 1. (B) Phased haplotypes at three sweeps, centred on the selected SNP (dashed line); columns are informative SNPs in genomic order (ticks, kb from the selected SNP) and dark grey marks the the allele on the carrier haplotype. Stars highlight swept populations. The same sweeps are shown with their zFst profiles and genomic scale in Fig. S6. (C) Left, the two routes drawn on the tree, with selected-allele frequencies at the tips and schematic dXY, π and d_A_ for the background genome (grey) and the selected haplotypes (black). Right, net divergence (d_A_) for 69 within-ecotype pairs of swept populations: selected haplotypes within 25 kb of the selected SNP (y) against the background genome (200 random 1 Mb windows without SHDRs), with 95% bootstrap intervals. Outline gives each pair’s call: green, shared via gene flow after the split (interval entirely below the 1:1 line); red, shared ancestral standing variation (interval at or above it); grey, unresolved. (D) Selected-allele frequency at the focal SNP of the 36 sweeps in swept and non-swept populations of the same ecotype.

We then asked how populations swept at the same region came to carry the same selected allele, either by gene flow after the populations split, or because each retained it from standing variation in their common ancestor and swept it independently. The two routes predict different sequence divergence between populations around the selected allele, which we measured as Nei’s net divergence, dA (*32*). Absolute divergence between haplotypes from two populations (dXY) reflects mutations that arose since the populations separated and variation already present in their common ancestor. Subtracting the average present-day diversity within the two populations (π), as an estimate of that ancestral variation, gives dA, the net divergence that built up since the two sets of haplotypes split (Fig. 4C). If the allele spread by gene flow, the haplotypes carrying it share a more recent common ancestor than haplotypes elsewhere in the genome, so their net divergence should be lower. If it was retained from the common ancestor, those haplotypes have been separate since before the split, so their net divergence should be at least as high. At each sweep, we took the selected allele to be the variant whose frequency differed most between swept and non-swept populations (Fig. S6), and called the phased haplotypes carrying it “carrier haplotypes”. For each pair of swept populations, we compared net divergence (dA) between their carrier haplotypes within 25 kb of the selected allele with net divergence between the same two populations in 200 random 1 Mb windows away from SHDRs (background windows; Fig. 4C).

In both ecotypes, gene flow was the main route by which selected alleles were shared (Fig. 4C). Carrier haplotypes had lower net divergence than the background windows at 12 of the 18 *Collinsia* sweeps and 11 of the 18 *Pedicularis* sweeps, indicating that the selected allele moved between populations after they split. At SHDR_076, for example, carrier haplotypes from Rabbit Meadow and Piute had a dA of 0.83 per kb, against 2.42 in the background windows (Fig. 4B, C). A sweep by itself is not expected to produce this pattern. Independent sweeps from ancestral standing variation reduce diversity within each population (π), but their carrier haplotypes have remained separate since the split, so net divergence stays at or above the background. It falls below the background only when carrier haplotypes were shared by gene flow after the split. Carrier haplotypes had higher net divergence than the background windows, as expected for standing variation, at one *Collinsia* and three *Pedicularis* sweeps, such as SHDR_108 (Rabbit Meadow and Glacier Lodge Road, dA 6.14 vs 2.02 per kb; Fig. S6). One of the gene-flow sweeps in each ecotype also showed this pattern in another pair of populations, and the remaining five *Collinsia* and four *Pedicularis* sweeps could not be resolved (Fig. S7A).

To test whether selected alleles were shared by gene flow more often than alleles not under selection, we applied the same comparison to alleles from the background windows that were as common in the swept populations as each selected allele (frequency within 0.1). Selected alleles showed the gene-flow pattern three to four times more often than these background alleles (*Collinsia*: 12 sweeps vs 2.8 expected, *P* = 7.7 × 10⁻⁷; *Pedicularis*: 11 vs 4.1, *P* = 3.4 × 10⁻⁴; Fig. S7B). The standing-variation pattern was no more frequent than at background alleles (*Collinsia* 2 vs 1.9; *Pedicularis* 4 vs 2.8). Selected alleles were therefore shared via gene flow more often than other alleles that the same populations share at the same frequency. Shared ancestral standing variation may still have contributed in *Pedicularis*, where three sweeps showed only that pattern. Carrier haplotypes at *Pedicularis* sweeps were also more diverged from the other ecotype than non-carrier haplotypes of the same ecotype were, more so than at *Collinsia* sweeps (median excess dXY 1.97 vs 0.24 per kb; Wilcoxon P = 0.0027; Fig. S8), consistent with older alleles or stronger barriers to gene flow between ecotypes at these loci.

To see how far selected alleles spread beyond the swept populations, we examined their frequency in the other populations of the same ecotype (Fig. 4D). At *Collinsia* sweeps, the selected allele was common even in *Collinsia* populations where no sweep was detected (median frequency 0.42; ≥ 5% in 22 of 25 population–sweep combinations; Fig. S9), as expected if alleles move readily among these weakly differentiated (low Fst) and more diverse (higher π), potentially larger populations. At *Pedicularis* sweeps, it was mostly absent from *Pedicularis* populations without a sweep (median frequency 0; ≥ 5% in 30% of combinations; Fig. S10). Gene flow among *Pedicularis* populations therefore moved selected alleles between the populations that swept, most of which feed on *P. semibarbata*, but rarely beyond them.

### *Collinsia* sweeps are enriched for P450 and taste-receptor genes

To find candidate genes, we took the annotated gene nearest to the peak of differentiation in each sweep as its focal gene. Of the 36 sweeps, 34 had a focal gene (17 per ecotype; Fig. 5; Fig. S11; Table S3). Because the syndromes comprise many unrelated traits, we did not expect the focal genes to share one function. Traits such as host acceptance and larval performance draw on large gene families, however, so selection could repeatedly target the same family. We therefore asked whether any gene family was more common among the focal genes of an ecotype than expected from its frequency in the genome. Two families were over-represented among *Collinsia* focal genes: cytochrome P450s (5 of 17; 0.15 expected; FDR = 1.5 × 10⁻⁴) and gustatory receptors (3 of 17; 0.04 expected; FDR = 0.002). Both remained over-represented when adjacent sweeps were merged (FDR = 0.002). No gene family was over-represented among *Pedicularis* focal genes (lowest FDR = 0.55).

**Fig. 5.**
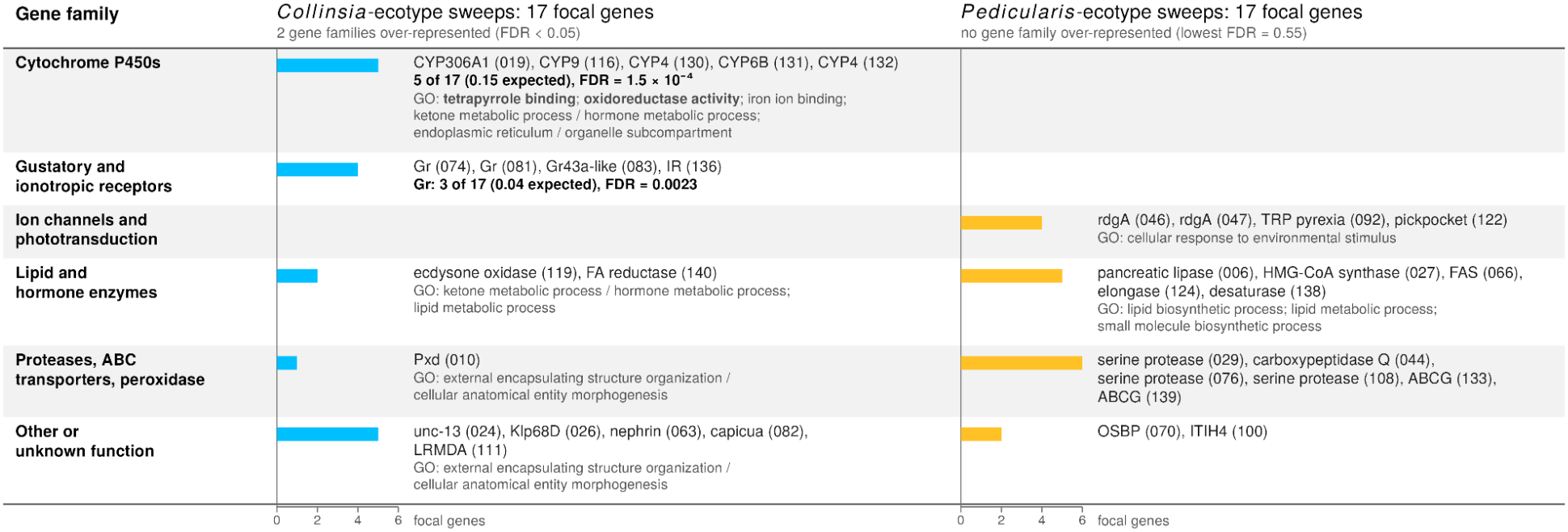
Gene families of the sweep focal genes. Each row is a gene family; bars give the number of focal genes in *Collinsia*-ecotype (left) and *Pedicularis*-ecotype (right) sweeps, and the genes are named with their SHDR in brackets. Bold, Pfam families significantly over-represented among the 17 focal genes of the ecotype, with the number expected from the family’s frequency in the genome and the false discovery rate (binomial test). Grey, GO terms enriched among the focal genes (parentchild test, P < 0.01); bold, GO terms that also have FDR < 0.05. Each term is shown on every family that carries at least half of its genes; terms carried by the same genes are joined by a slash. Not shown: the *Pedicularis* term catalytic activity (13 focal genes from 13 SHDRs), which spans most families.

The five *Collinsia* P450s each lay in a different sweep (Fig. S12). Two belong to subfamilies that metabolise plant toxins in Lepidoptera (CYP6B and CYP9A) (*34*, *35*), two are CYP4s, which oxidise lipids and hormones in insects (*36*), and one, CYP306A1, catalyses a step in the synthesis of ecdysone, the hormone that triggers moulting (*37*). Another *Collinsia* focal gene, ecdysone oxidase, inactivates the same hormone (*38*). The remaining *Collinsia* focal genes included an ionotropic receptor, a fatty acyl-CoA reductase and a peroxidase involved in eggshell hardening (SHDR_010) (*39*). *Pedicularis* focal genes included five lipid enzymes (HMG-CoA synthase, fatty acid synthase, a fatty acid elongase, an acyl-CoA desaturase and a pancreatic lipase), three trypsin-like serine proteases, two ABCG transporters, two diacylglycerol kinases (rdgA) in adjacent sweeps, and two channels with roles in heat tolerance (pyrexia) (*40*) and water taste (ppk28) (*41*) in *Drosophila*. None was a P450.

Gene ontology terms showed the same contrast (Fig. 5; Table S4). Two terms carried by the P450s were enriched among *Collinsia* focal genes after correction for multiple testing (tetrapyrrole binding, FDR = 2.0 × 10⁻⁴; oxidoreductase activity, FDR = 0.004), whereas none was among *Pedicularis* focal genes, where the strongest signal came from the lipid enzymes (lipid biosynthetic process, FDR = 0.06). The gustatory receptors produced no enriched term, because one has no annotation, so only the family test detected them. The focal genes of the *Collinsia* ecotype thus correspond well to three components of its host syndrome: female host preference (gustatory receptors), larval performance on the host (cytochrome P450s), and completing development before the host senesces (ecdysone synthesis and inactivation).

## Discussion

Adapting to a new environment often requires a whole syndrome of traits to evolve together, yet how such syndromes arise and persist in the face of gene flow remains poorly understood. Answering this requires a syndrome known to be under strong selection in the field and that has evolved repeatedly across replicated populations. The host ecotypes of Edith’s checkerspot butterfly meet both conditions. By comparing geographically replicated *Collinsia*- and *Pedicularis*-adapted populations, we find 36 ecotype-specific selective sweeps whose alleles were shared among populations mainly via gene flow. Rather than being locked together in a single non-recombining block, the sweeps of each ecotype are spread across 12 of the 30 autosomes.

### Selection, not linkage, maintains the adaptive syndrome

Such an unlinked architecture is not what gene flow is expected to favour. Recombination between ecotypes should break up co-adapted combinations of traits, favouring few, tightly linked loci or non-recombining blocks (*6*, *7*). In the butterfly *Heliconius charithonia*, for example, three inversions are locally adaptive although the rest of the genome is weakly differentiated across the species’ range (*42*). Gene flow between the two *E. editha* ecotypes is likely ongoing. Their populations are interspersed geographically, their hybrids are intrinsically viable and fertile (*8*), they are less differentiated genome-wide than *Pedicularis*-feeding populations are from one another, and both *C. tinctoria*-feeding populations carry ancestry from *Pedicularis*-feeding populations (Fig. 4A). Genomic clustering of syndrome loci would therefore be expected, but it is favoured only when selection on each locus is weak relative to gene flow. Under strong enough selection, unlinked loci can each be maintained on their own (*24*). In *E. editha*, the strength of selection has been measured directly in the field. Hybrids between the ecotypes have intermediate traits that reduce larval growth or survival on host plants by 15–70%, placing them in a fitness valley between the parental peaks (*8*), and selection on female preference is stabilising in both ecotypes (*43*). Together, previous field experiments and genomic sweeps spread across chromosomes indicate that selection in this system is strong enough for a syndrome to persist without being locked into a non-recombining block.

The architecture of the *E. editha* syndrome also fits a broader pattern across adaptive syndromes. Discrete morphs that coexist within a single population, such as male mating morphs in the ruff (*22*, *23*), social forms in fire ants (*44*) and mimicry morphs in Heliconius numata (*45*), tend to be controlled by one non-recombining block. In contrast, multi-trait ecotypes and host races that occupy different habitats or hosts, such as host specialisation in Drosophila sechellia (*5*), pea aphid host races (*46*) and marine–freshwater sticklebacks (*4*), more often involve many regions distributed across the genome. *E. editha* clearly belongs to this second group. This suggests that how a syndrome is maintained, by balancing selection among morphs within a population or by strong divergent selection between locally adapted ecotypes, may predict its genomic architecture better than the traits involved or the specific environment it is adapted to.

### Gene flow both threatens and builds adaptive syndromes

How a syndrome persists does not explain how it was assembled in each population. In both ecotypes, the same selected alleles were reused across geographically distant populations, shared mainly via gene flow. This sharing was more frequent than expected for other alleles shared by the same populations at similar frequencies, even among the more strongly differentiated *Pedicularis* populations. Gene flow is a familiar source of adaptive alleles for single traits, both among populations and between species: insecticide resistance has spread rapidly among populations of *Anopheles gambiae* (*47*), and introgressed between Brazilian megapest moth species (*48*). Syndromes are harder to rebuild, because alleles at many loci must come together. In the best-studied cases, they have been reassembled mostly from old standing variation, as in sticklebacks (*4*), or through non-recombining blocks: in *Littorina* snails transplanted to a new shore, for example, inversions carried the most predictable part of a multi-trait ecotypic shift within about 58 generations (*49*). *E. editha* shows that a syndrome under strong selection can instead be assembled from alleles in many regions distributed across the genome, shared among populations of the same ecotype. Gene flow and old standing variation need not be alternatives: in *Pedicularis*, most alleles that moved between populations by gene flow were themselves older than the split between the ecotypes; the alleles are old but reached the populations where they were subject to sweeps only recently. Gene flow within ecotypes therefore supplies the parts of a syndrome that gene flow between ecotypes threatens to break apart.

### Host ecology may shape how readily, when and which alleles are selected

Although gene flow supplied selected alleles in both ecotypes, the ecotypes differed in how readily alleles moved among populations, and host ecology may explain both. *Collinsia* populations were far less differentiated than *Pedicularis* populations, despite being similarly far apart (Fig. 1), and selected alleles were common even in *Collinsia* populations without a sweep, whereas they rarely occurred beyond the swept populations in *Pedicularis* (Fig. 4D). *Collinsia* is a short-lived annual, and butterflies that mistime their development on it can suffer population crashes and local extinction, followed by recolonisation (*50*, *51*). Such boom-and-bust dynamics could move alleles among populations even when individual butterflies are highly sedentary (*26*). In *Pedicularis*, shared ancestral standing variation may also have contributed, as three sweeps showed only that pattern. *Pedicularis* is a close relative of *Castilleja*, the likely ancestral host of *E. editha* (*52*). *Castilleja* is often used as a secondary or alternative host to *Pedicularis*, so adapting to it may have reused variation that was already present before these populations diverged. How easily a syndrome is assembled may thus depend on how stable a resource is, and on how closely it resembles those used in the past.

Host ecology may also explain which genes were under selection. *Collinsia* sweeps were enriched for cytochrome P450s, enzymes that often break down plant compounds, and for taste receptors, whereas no gene family stood out among *Pedicularis* sweeps. *C. torreyi* is a nutritionally poor food plant, with about a third of the nitrogen of *P. semibarbata* (Note S1, Fig. S13). Herbivores on nitrogen-poor plants often compensate by eating more, which increases their intake of plant defensive chemicals (*53*). If *E. editha* larvae do the same, while racing to finish development before their host dies (*43*), selection on how they process plant compounds should be strong. Taste receptors, in turn, point to selection on how females recognise the right plant to lay their eggs on (*28*). These links remain to be tested, but they show what becomes possible when genomic data meet a well-studied natural history. Decades of observational and experimental work on these ecotypes lets us ask not only which regions are under selection, but why: how a mosaic of hosts that differ in phenology, nutritional quality and history of use by the butterfly may shape how readily adaptive alleles spread, which genes they affect and how old they are.

### A distributed architecture may let syndromes adapt to a changing world

The same ecological factors that shaped this syndrome are now changing faster than ever under human activity, and change does not always occur in synchrony. Host phenology, host chemistry and microclimate can each shift at different rates and in different directions. A syndrome whose components can evolve semi-independently could track the parts of the environment that change, without breaking the parts that are still well matched. The history of *E. editha* shows that host shifts do not require the whole syndrome to change at once: when the *Pedicularis*-adapted population at Rabbit Meadow colonised *Collinsia*, female host preference shifted within years, while oviposition behaviour lagged behind (*28*, *29*).

Thermal environments offer a current example of the same process. Oviposition height is shifting upwards in some *Pedicularis*-adapted populations, possibly in response to rising ground-level temperatures (*54*)*. E. editha* eggs in *Pedicularis* plants are traditionally laid low to avoid incidental predation and already experience heat close to their upper thermal limits (*55*, *56*). With climate change, the oviposition height component of the syndrome is under stronger thermal selection, while its host-use core, preference for *Pedicularis* and larval performance on it, is not. If the syndrome were encoded in a single non-recombining block, selection on oviposition height would risk changing the co-adapted host-use traits inherited with it. Such blocks are also slow to build, and they accumulate recessive load (*25*). By contrast, when the traits are encoded by unlinked regions, recombination allows a new oviposition allele to spread on any background, so egg height can shift while host use stays the same. While most US butterflies declined sharply in abundance between 2000 and 2020, including two *Euphydryas* congeners, *E. editha* increased overall (*57*). We hypothesise that this resilience may be helped by the unlinked architecture of the host syndrome, which allows its components to adapt to conditions that change asynchronously.

Predicting how species respond to rapid environmental change requires knowing how complex adaptations are built and maintained. Our results show that under strong selection an adaptive host syndrome with an unlinked architecture can persist in the face of gene flow, and that gene flow can even facilitate its evolution. Species whose adaptations are built in this way may be able to reassemble and adjust them, part by part, keeping pace with rapidly changing environments.

## Methods

### Sampling across ecotypes, DNA extraction, library preparation, and sequencing

Wild-caught adult butterflies were sampled mostly during the 2024-2025 seasons from populations across the *Euphydryas editha* distribution range in California, United States (Data S1). We sampled nine populations for this study: seven populations across the slopes of the Sierra mountain range (north to south: Leek Springs, Midpines, Tamarack, Glacier Lodge Road, Rabbit Meadow, Mineral King, Piute), as well as two populations west of the Central Valley (Del Puerto Canyon, Pinnacles, Fig. 1C). This sampling covers the two focal ecotypes of this paper, *Collinsia*-adapted populations and *Pedicularis*-adapted populations (Fig. 1A). Within each ecotype, we included populations specializing on two different host-plant species: for the *Pedicularis* genus, *Pedicularis semibarbata* (Rabbit Meadow, Glacier Lodge Road, Piute) and *Pedicularis densiflora* (Del Puerto Canyon, Pinnacles), and for the *Collinsia* genus, *Collinsia torreyi* (Leek Springs, Tamarack) and *Collinsia tinctoria* (Midpines, Mineral King). Host use of each population was taken from published records (*8*, *31*, *43*) and from continued field monitoring by M.C.S. and C.Par. The exception was Glacier Lodge Road, which was sampled for the first time in this study. We assigned it to the *Pedicularis* ecotype because it grouped with Rabbit Meadow, a *P. semibarbata*-feeding population, in genome-wide PCA and ancestry (Fig. 1D and Fig. 4A), but confirming its field host use would require behavioural assays beyond the scope of this study. Populations whose main host is *Pedicularis* often also use *Castilleja*, which belongs to the same family (Orobanchaceae), whereas *Collinsia* belongs to a different family (Plantaginaceae) and *Collinsia*-feeding populations are almost always monophagous (*31*, *43*).

For this study we included a total of 151 *Euphydryas editha* individuals, with at most 25 and at least 5 individuals per population, and 12 individuals from the sister species, *Euphydryas chalcedona*, for rooting a phylogeny. Butterflies were caught as flying adults with hand nets and preserved in DMSO directly in the field. Genomic DNA was extracted from two legs and a small amount of attached thoracic muscle from each adult individual preserved in DMSO. Tissue was digested with Proteinase K and treated with RNase A, and DNA was then purified with homemade carboxyl-coated magnetic beads. DNA concentration was measured with a Qubit fluorometer (Thermo Fisher Scientific), and extracts were normalised before library preparation. Whole-genome sequencing libraries were prepared with a Tn5 transposase-based tagmentation protocol adapted from Picelli et al. (*58*), using 20 ng of DNA per library. Libraries were amplified and indexed in a 9-cycle PCR with a unique combination of i5 and i7 index primers for each individual, and size-selected with a double-sided bead clean-up. Individual libraries were then pooled and cleaned again with beads. The pooled libraries were sequenced at the National Genomics Infrastructure (NGI) Stockholm, SciLifeLab, on an Illumina NovaSeq X Plus platform.

### Read mapping and quality control

Raw sequencing reads were processed through the grenepipe pipeline (v0.15.0; (*59*)), implemented in Snakemake (*60*). Reads were aligned to the *Euphydryas editha* reference assembly (v1; (*61*)). Quality control and adapter trimming were conducted using fastp (*62*), filtering out reads shorter than 36 bp post-trimming and classifying bases with a Phred score below 20 as low quality. Cleaned paired-end reads were mapped using default parameters in BWA-MEM2 (*63*). We removed optical and PCR duplicates using Picard MarkDuplicates (*64*) and soft-clipped overlapping read-pair ends via bamUtil clipOverlap to prevent double-counting bases at lower coverage depth. Alignment metrics and genome coverage were inspected using Qualimap (*65*) and aggregated with MultiQC (*66*). These processed, duplicate-filtered alignments served as the primary input for all subsequent genomic analyses. Per-individual sequencing depth was estimated with mosdepth (*67*) in 50 kb windows, counting only reads with mapping quality ≥ 20, and summarised as the median window depth across the autosomes (Table S5). Individuals were sequenced to a mean autosomal depth of 8.1× (median 8.0×, range 1.6–13.8×; Table S5). Given this low to medium coverage and slight variation in sample size across populations, most downstream analyses were performed on genotype likelihoods rather than called genotypes, which accounts for genotype uncertainty (*68*). Analysis-specific settings are given in the sections below.

### Genomewide population structure (PCA) and differentiation (Fst)

To describe genome-wide population structure, we performed a principal component analysis (PCA) on genotype likelihoods. We used a balanced subsample of at most eight individuals per population (68 individuals in total: eight from each of seven populations, plus all seven from Pinnacles and all five from Del Puerto Canyon). Genotype likelihoods were estimated genome-wide in ANGSD v0.941 (*68*) using the SAMtools model (-GL 1). Major and minor alleles were inferred from the data (-doMajorMinor 1), and only sites with a SNP p-value < 10⁻³ were retained. Reads with mapping quality < 30 and bases with quality < 20 were discarded. To reduce computation, reads were randomly subsampled to 50% (-downSample 0.5). This yielded 77,946,884 SNPs. A covariance matrix was estimated from these genotype likelihoods in PCAngsd v1.36.4 (*69*) and eigen-decomposed in R.

Next, to understand genomic differentiation between populations and ecotypes, we estimated pairwise Fst between all 36 possible population pairs using all 151 individuals from the nine populations. For each population, site allele frequency likelihoods were calculated in ANGSD v0.940 (*68*) from genotype likelihoods (SAMtools model,-GL 1;-doSaf 1), using the reference genome as the ancestral state, for the 31 chromosome-scale scaffolds (≥ 1 Mb). Reads that were not properly paired, were flagged as duplicates, secondary or failed quality checks, or had mapping quality < 20 were discarded (-remove_bads 1,-only_proper_pairs 1,-minMapQ 20), as were bases with quality < 13 (ANGSD default). To exclude collapsed repeats and paralogous regions, sites whose total depth across all individuals of a population exceeded five times the expected total depth (mean per-individual depth × number of individuals) were removed (-setMaxDepth 170–1,486, depending on the population). For each pair, a two-dimensional site frequency spectrum was estimated with realSFS and used as a prior to calculate Reynolds’ Fst (realSFS fst index,-whichFst 0) in 50 kb windows with 10 kb steps (realSFS fst stats2). The Z chromosome (CAKOGL010000026) was excluded from all downstream analyses. Genome-wide Fst for each pair was the mean of per-window Fst, weighted by the number of sites per window. Pairs were grouped as within *Collinsia* (n = 6), within *Pedicularis* (n = 10) or between ecotypes (n = 20). We tested whether median Fst differed between ecotype-based population groupings by permuting ecotypes among the nine populations (9,999 permutations, two-tailed on the difference in group medians). Permuting populations rather than pairs accounts for the non-independence of pairs that share a population (Fig 1B).

### Evolutionary history and ancestry across populations

We estimated relationships among the nine *E. editha* populations with TreeMix v1.13 (*70*), without migration edges. SNPs were called in ANGSD v0.940 jointly on the 151 *E. editha* and 12 *E. chalcedona* individuals (SNP p < 10⁻⁶, minor-allele frequency ≥ 0.05, data in ≥ 50% of individuals, mapping quality ≥ 20, autosomes only) and thinned to one SNP per 10 kb. Population allele counts were derived from ANGSD allele frequencies estimated within each population. The tree was built from the 38,716 SNPs with data in all ten groups and rooted with *E. chalcedona* (-global, -k 100, i.e. blocks of about 1 Mb). To estimate support without the distant outgroup, we repeated the analysis on the nine *E. editha* populations only (40,810 SNPs polymorphic within *E. editha*) with 100 block-bootstrap replicates. Each node of the rooted tree is labelled with the percentage of bootstrap trees that contain the same split of populations (Fig. 4A).

Ancestry proportions were estimated with NGSadmix (*71*) (distributed with ANGSD v0.940) from the genotype likelihoods used for the genome-wide PCA (Figure 1D): 68 individuals, at most eight per population (n=5-8), computed in ANGSD v0.941 (*68*) with -GL 1, SNP p < 10^-3^, mapq> 30, q>20 and reads downsampled to 50%. We removed the Z chromosome (CAKOGL010000026) and unplaced contigs and kept the first SNP in each 20 kb window (28,705 SNPs) to reduce linkage disequilibrium. NGSadmix was run for K = 2–6 with ten seeds each (-minMaf 0.05); a K was considered converged if at least three runs were within two log-likelihood units of the best, and the best run is reported. Each cluster was assigned to the populations averaging more than 50% ancestry in it, and ancestry from clusters of other populations is reported as non-own ancestry. Figure 4A shows K = 4, the highest K that converged. Model fit was assessed with evalAdmix (*72*) on the best run of each K, as the mean residual correlation among individuals of each population (near zero indicates a good fit).

### Window-based differentiation (Fst), divergence (dXY) and diversity statistics (π, Tajima’s D) across the genome

To identify regions of high differentiation between populations, we used the windowed Fst estimates described above (50 kb windows, 10 kb steps). Within each of the 36 pairwise comparisons, window Fst was standardized to zFst = (Fst − mean Fst) / SD Fst across all windows of that comparison, which accounts for differences in genome-wide differentiation among population pairs (Fig 2).

Absolute divergence (dXY) was estimated for all 36 population pairs in the same windows, from per-population allele frequencies. These allele frequencies were estimated for each population in ANGSD v0.940 (*68*) from genotype likelihoods (-GL 1, -doMaf 1, -skipTriallelic 1), using the same read filters and per-population maximum depth as for Fst. The reference allele was set as the major allele in all populations (-doMajorMinor 4), so that frequencies referred to the same allele across populations. No SNP p-value filter was applied, so monomorphic sites were retained and dXY could be expressed per base pair. Allele-frequency files were reduced to the sites present in all nine populations, so that all pairs were compared on the same sites. Per-site dXY was calculated with dXYWindow (PopGenomicsTools; (*73*)), counting only sites with data from at least five individuals in each population (-minind 5). It was then summed in 50 kb windows with 10 kb steps and divided by the number of contributing sites per window. Genome-wide dXY for each pair was the sum of per-site dXY across non-overlapping 50 kb windows divided by the total number of sites.

We estimated nucleotide diversity (π) and Tajima’s D for each population from genotype likelihoods, using all sequenced individuals (Rabbit Meadow, Piute, Leek Springs and Tamarack, n = 25; Midpines, n = 23; Mineral King and Glacier Lodge Road, n = 8; Pinnacles, n = 7; Del Puerto Canyon, n = 5). For each population, site allele frequency likelihoods were computed in ANGSD v0.940 as above (*68*), and a folded site frequency spectrum was estimated with realSFS. Using this spectrum as a prior, per-site thetas were estimated (-doThetas 1,-pest) and summarized in 50 kb windows with 10 kb steps with thetaStat do_stat. Genome-wide π was calculated as the sum of Tajima’s θπ across non-overlapping 50 kb windows divided by the total number of sites, and genome-wide Tajima’s D as the unweighted mean of those window values, with standard errors calculated across them. Ecotype means were calculated as the unweighted means of population values. For all window-based statistics, the Z chromosome (CAKOGL010000026) and windows without sites were excluded, leaving 57,216–57,220 windows per population for π and Tajima’s D. The same windowed statistics (π calculated as θπ divided by the number of sites per window) were used in the SHDR analyses below.

### Size-matched genome-wide null for diversity statistics

To characterize the selection history of each SHDR, we compared within-population diversity and between-population divergence inside each SHDR with a size-matched genome-wide null. For each population, nucleotide diversity (π, Tajima’s θπ divided by the number of sites) and Tajima’s D were taken from ANGSD thetaStat windows, and dXY was taken per population pair as above. An SHDR spanning N windows was summarized by the mean, minimum and maximum of each statistic across the windows whose midpoint fell inside it. For each population (or pair) and each SHDR size N, we built an exact null from every block of N consecutive windows within chromosomes across the genome. Blocks never spanned across two chromosomes. Each SHDR summary statistic was compared with the same summary across all null blocks; for example, the SHDR minimum was compared with the minima of all null blocks. The percentile of the SHDR was the proportion of null blocks with a lower value, with ties counted as half. Using a separate null for each population and each SHDR size accounts for differences in baseline diversity among populations. It also accounts for the fact that extreme minima and maxima become more likely as regions get larger. A value was considered low if it fell below the 10th percentile of its null, and high if it fell above the 90th percentile.

### Identifying shared highly differentiated regions (SHDRs)

To find regions repeatedly differentiated between ecotypes, we identified highly differentiated regions shared across different ecotypes and populations (*11*, *74*). We called these shared highly differentiated regions from the 20 between-ecotype comparisons only. Within-ecotype comparisons were not used to call these regions and served only as a reference. Across between-ecotype comparisons, windows with zFst > 4 were classed as outliers. Overlapping or adjacent outlier windows within a pairwise comparison were merged into outlier intervals (merge gap 0 bp) and outlier intervals that overlapped across comparisons were then merged into candidate regions, which we call shared highly differentiated regions (SHDRs) (*11*). For each SHDR, we recorded which populations were involved in the pairwise comparisons supporting it. A region was kept as an SHDR if these comparisons involved at least two *Collinsia* and at least two *Pedicularis* populations. A region therefore had to be differentiated in at least two independent population pairs, replicated on both sides of the ecotype divide. This yielded 140 SHDRs (from 12,326 outlier windows, 1,862 outlier intervals and 299 candidate regions) (Fig 2, Data S2). Together they covered 28.15 Mb, with a median length of 145 kb (range 50–1,100 kb).

### Local PCA along the genome and identifying putative inversions

We used local principal component analysis (local PCA) (*75*) for two purposes: as an independent check on the SHDRs that uses no population or host labels, and to identify putative inversions. Genotype likelihoods for all 151 individuals were estimated in ANGSD v0.940 (*68*) on the 30 autosomal scaffolds (-GL 1,-doMajorMinor 1, SNP p < 10⁻⁶, mapping and base quality ≥ 20, data in ≥ 75% of individuals, total depth ≤ 6,000), giving 86,673,662 SNPs. These were divided into 17,349 non-overlapping windows of 5,000 SNPs (mean 33 kb), and for each window a covariance matrix and its first five principal components were estimated in PCAngsd v1.36.4 (*69*). Distances between windows were calculated from these PCs following lostruct (*75*) and summarised by multidimensional scaling (MDS) on two axes; windows more than two standard deviations from the mean on either axis were called outliers.

The MDS places each window by how its local population structure differs from the rest of the genome, so outlier windows fall into four categories: high or low values on each of the two axes. Because the sign of an MDS axis is arbitrary, we first identified which category contained the SHDRs. This was the high end of axis 1: 345 of its 522 windows overlapped an SHDR, compared with 0–10 windows in each of the other three categories. We then tested whether SHDRs coincide with these windows more often than expected by chance. For each of the 140 SHDRs, we recorded whether it overlapped at least one high-axis-1 window, and compared the total with 1,000 random placements of each SHDR on its own scaffold, keeping its length.

To describe population structure across a set of windows, we summed their covariance matrices and ran a PCA on the sum (merged PCA). We did this for four sets: windows outside SHDRs, all SHDRs, *Collinsia*-sweep SHDRs and *Pedicularis*-sweep SHDRs. For each merged PCA, we calculated how much of the variance among the nine population means was explained by ecotype (*Collinsia* versus *Pedicularis*), using the first five PCs, each scaled by the square root of its eigenvalue.

We then used these local PCAs to scan for putative inversions. Local PCA can only detect large inversions, spanning many windows, that segregate within the sample: these suppress recombination over long stretches and split individuals into the two homokaryotypes and the heterokaryotype. Smaller inversions, or arrangements fixed in all sampled individuals, would not be detected. To screen for such inversions, we treated long runs of outlier windows (at least six consecutive 5 k SNP outlier windows, about 200 kb) as candidate regions (21 regions), and called a region inversion-like when individuals formed three groups along PC1, with the middle group intermediate and at least one population carrying more than one group, and when this grouping held across the region but not in the flanking sequence. For the one region that followed this pattern (chr11:17.8 - 23.9 Mb), we estimated per-individual heterozygosity from the folded site frequency spectrum in ANGSD (realSFS; mapping quality ≥ 30, base quality ≥ 20, depth 4–100) across the region, in 500 kb windows along the scaffold and in a neutral region on the same scaffold (5.0–7.25 Mb), and read depth with SAMtools coverage. Under an inversion, heterokaryotypes should show about twice the heterozygosity of either homokaryotype.

### Classifying SHDRs by diversity signature and host species

To match SHDRs with the genomic summary statistics that corresponded to the region of the genome they cover, we assigned each SHDR to one of five mutually exclusive classes: sweep signatures (further split by the ecotype in which they occurred), maintained divergent haplotypes, diversity peaks, background/linked selection and unclassified SHDRs that did not meet any of the previous criteria. A summary statistic value for a particular SHDR was considered low if it fell below the 10th percentile of its null, and high if it fell above the 90th, as described above. We based the classification on the minimum (for reduced diversity) and maximum (for elevated diversity or divergence) of each statistic, rather than its mean or median as SHDRs often span several windows, whereas signatures of selection such as a sweep trough or a diversity peak may be confined to part of the region, so averaging across the whole SHDR would dilute a localised signal with flanking windows. Because each SHDR minimum or maximum was compared with the minima or maxima of null blocks of the same size, this approach does not favour longer SHDRs, in which extreme values are more likely to be found by chance (Fig. 3A).

1. **Sweep signature in one ecotype:** at least two populations of that ecotype with both minimum π and minimum Tajima’s D low (in the same populations), and a maximum of one population of the other ecotype with low minimum π.
2. **Maintained divergent haplotypes:** maximum π and maximum Tajima’s D high in at least two populations of both ecotypes, and maximum dXY high in more than half of the between-ecotype population pairs. This is consistent with long-term balancing selection or a structural variant.
3. **Diversity peak:** maximum π high in at least two populations of one or both ecotypes. This is consistent with locally adapted haplotypes maintained under migration–selection balance (*76*).
4. **Global adaptation or background selection:** minimum π low in at least two populations of both ecotypes, and maximum dXY not high in more than half of the between-ecotype population pairs. Tajima’s D was not used for this class. Reduced diversity in both ecotypes without elevated between-ecotype divergence is consistent with background selection or global adaptation acting in both ecotypes (*33*), for example in regions of low recombination, rather than with host-specific selection.
5. **Unclassified:** SHDRs falling into none of the above classes.

SHDRs meeting the criteria for more than one class were assigned by priority (sweep signature > maintained divergent haplotypes > diversity peak > background/linked selection) (Data S2). Because two populations can come from a single host-plant species, we also recorded which host species carried each sweep and diversity peak (*Collinsia*: *C. torreyi* n = 2, *C. tinctoria* n = 2; *Pedicularis*: *P. densiflora* n = 2, *P. semibarbata* n = 3). A signal was attributed to a host species if at least one of its populations carried it. Signals were labelled as restricted to one host species or shared by both species of the host genus (Data S2).

### Phased Haplotypes and Routes of Allele Sharing Between Populations

For each of the 36 sweeps identified (18 *Collinsia*, 18 *Pedicularis*), we called genotypes within 500 kb of the sweep peak, defined as the centre of the 50 kb window with the highest between-ecotype zFst. We did this for the 151 *E. editha* with bcftools mpileup and call (v1.21; mapping quality ≥ 20, base quality ≥ 13), keeping biallelic SNPs with QUAL ≥ 30 and total depth ≤ 2 × the region median. Genotypes were inferred from genotype likelihoods and phased with Beagle 4.1 (gl mode, retaining sites with allelic r² ≥ 0.8, then gt mode), giving a median of 103,645 phased SNPs per region (range 53,021–149,770). Within the 50 kb peak window, (i) the selected SNP was the SNP with the largest difference in mean allele frequency between the swept populations and all other *E. editha* populations; (ii) the selected allele was the allele more common in the swept populations; and (iii) haplotypes carrying it were termed carrier haplotypes. To account for monomorphic sites and sites that could not be called, dXY and π in all analyses below were divided by the number of callable sites, variant or not (reference A/C/G/T; total depth 0.5–2 × the region median; any variant a phased biallelic SNP with QUAL ≥ 30), counting only SNPs at those sites, as in pixy (*77*).

To determine whether populations of the same ecotype shared the selected allele through gene flow after they split or as standing variation from before the split, we compared net divergence at carrier haplotypes with that of the background windows (hereafter, the route test). Net divergence, dA = dXY − (πX + πY)/2 (*78*), subtracts within-population diversity from between-population divergence and so measures divergence accumulated since the two sets of lineages last shared an ancestral population. Comparing divergence at an adaptive locus with that of the genome has been used to distinguish gene flow between species from shared ancestral variation (*79*, *80*). If the selected allele spread between populations by gene flow after they split, carrier haplotypes from the two populations share a common ancestor more recent than the split, and their dA is lower than that of the background; if it was shared as ancestral standing variation, carrier lineages trace back to before the population split, and their dA is at least as high.

We compared every pair of populations of the same ecotype swept at the same sweep, each with at least four carrier haplotypes (69 pairs at 36 sweeps). For each pair, we estimated dA per kb of callable sites (i) among carrier haplotypes within 25 kb of the selected SNP, with π computed among carrier haplotypes and excluding haplotype pairs from the same individual, and (ii) among all haplotypes of the two populations in 200 random 1 Mb background windows (autosomal, at least 500 kb from any SHDR and 100 kb from scaffold ends, outside the chromosome 11 inversion region; called and phased as for the sweeps). ΔdA, carrier dA minus background dA, was given a 95% interval from 500 bootstrap replicates resampling individuals within populations, recomputing both terms in each replicate. A pair was classified as shared via gene flow when the upper limit of ΔdA was below zero, as shared ancestral standing variation when the lower limit was ≥ 0 (which includes gene flow before the split), and as unresolved otherwise. Each sweep was classified as gene flow, standing variation, both, or unresolved from its pairs, ignoring unresolved pairs unless all of its pairs were unresolved.

To ask how often the route test calls gene flow for alleles not under selection, we ran it on background alleles: alleles in the background windows matched in frequency to the selected allele. For each background window and each of the 36 sweeps (7,200 tests), we picked a random allele within 25 kb of the window centre with frequency in that sweep’s swept populations = selected allele frequency ± 0.1 and at most 0.95 across all *E. editha*, and ran the route test on those populations with the same rules, at callable sites within 25 kb of that allele, using the other 199 windows as the background. Because the bootstrap captures the sampling of individuals but not how ΔdA varies among 50 kb regions, the expected counts include calls that arise from that variation alone. A sweep’s chance of a gene-flow call was the fraction of its 200 tests called gene flow (or both). Summed over the 18 sweeps of an ecotype, this gives the number of gene-flow sweeps expected by chance, with *P* from the Poisson-binomial distribution. Standing-variation calls were treated in the same way.

### Divergence of Carrier Haplotypes from the Other Ecotype

To ask whether the selected alleles arose before or after the ecotypes split, for each sweep, we tested whether carrier haplotypes were more diverged from the other ecotype than non-carrier haplotypes of the same ecotype (Fig. S8A). At callable sites within 25 kb of the selected SNP, we computed dXY between own-ecotype carrier haplotypes and other-ecotype non-carrier haplotypes, and between own-ecotype non-carrier haplotypes and the same other-ecotype haplotypes, and took the difference. We used dXY rather than dA because a sweep reduces diversity among carrier haplotypes, which raises dA. Because the three sets of haplotypes come from different populations, we subtracted the same difference computed for the same individuals’ haplotypes in the background windows (ΔdXY), to account for genome-wide differences among those populations. Intervals (95%) came from 500 bootstrap replicates resampling individuals within populations. ΔdXY above zero is expected if the selected allele is older than the ecotype split, or if the region has exchanged less between ecotypes than the rest of the genome; ΔdXY below zero is expected if the carrier haplotype was shared with the other ecotype. A sweep was called older than the ecotype split when the lower limit of its ΔdXY interval was above zero. We compared ΔdXY between ecotypes with a Wilcoxon rank-sum test.

### Focal genes in sweeps and enrichment tests

To identify candidate genes in sweep regions and test whether they share functions, we annotated the longest isoform of each of the 23,193 protein-coding genes in the *E. editha* genome (*61*) by blastp (BLAST+; e < 10⁻⁵) (*81*) against the proteomes of the closely related *Melitaea cinxia* (GCF_905220565.1), the well-annotated moth *Bombyx mori* (GCF_030269925.1) and *Drosophila melanogaster* (GCF_000001215.4), and by hmmsearch (HMMER; (*82*) against Pfam-A 38.2 (*83*). Genes were named from their best *B. mori* hit (≥ 40% identity, ≥ 50% coverage), else their best *M. cinxia* hit (≥ 30%, ≥ 50%), else their Pfam domains. We excluded genes with neither a BLAST-derived name nor a non-TE Pfam domain, and transposable element (TE)-derived genes, identified from names, Pfam domains or BLAST hits mainly to transposon-derived proteins, retaining 13,388 genes. GO terms were transferred from NCBI gene2go via each gene’s best *B. mori* and *D. melanogaster* hits. In each sweep SHDR, the focal gene was the retained gene nearest the zFst peak, giving 34 focal genes (17 per ecotype; SHDR_005 and SHDR_089 had none).

We tested the focal genes of each ecotype for over-represented GO terms and gene families. GO enrichment was tested with topGO 2.62.0 ((*84*); GO.db 3.22.0) using Fisher’s exact test and the parentchild algorithm (*85*), for terms annotated to ≥ 5 of the 12,215 retained genes with GO terms; terms with p < 0.01 were considered enriched, and Benjamini–Hochberg (BH) FDR is reported (*86*). Because GO terms are transferred by homology, they are incomplete for fast-evolving lepidopteran gene families. We therefore also tested Pfam families directly: for each of the 417 families carried by ≥ 10 retained genes, we compared the number of focal genes carrying it with a binomial expectation from its frequency among retained genes (BH FDR). Because adjacent sweeps may not be independent, we repeated both tests after merging SHDR_046/047 and SHDR_130/131 (same ecotype and contig, < 500 kb apart, overlapping swept populations) and report results that held up.

## Data availability, author contributions, acknowledgements

## Acknowledgments

We thank Jules Paraskevopoulos, Jayme M. M. Lewthwaite, Zac MacDonald, and Dennis Ray for help with field collections and logistics. We thank the Montejo-Kovacevich and Backström labs for feedback. Sequencing was performed by the National Genomics Infrastructure (NGI) in Stockholm, funded by the Science for Life Laboratory, the Knut and Alice Wallenberg Foundation and the Swedish Research Council.

## Author contributions

Conceptualization: G.M.-K., M.C.S., C.Par., C.W.W. Field collections: V.M., J.W., E.P., C.Par., M.C.S., G.M.-K. Laboratory work: C.P., V.M., J.W., V.L.A., G.M.-K. Formal analysis and visualisation: V.M, P.V., J.W., G.M.-K. Funding acquisition: G.M.-K. Writing, original draft: V.M, G.M.-K. Writing, review and editing: all authors.

## Data and materials availability

Raw sequencing reads for the 151 genomes are available at the European Nucleotide Archive under BioProject [PRJEBXXXXX, TBC]. Code for all analyses is available at [GitHub URL TBC] and archived at Zenodo ([DOI], TBC). Sample metadata, SHDR and sweep coordinates, and the data underlying the figures are provided in the Supplementary Materials and at Zenodo.

