## Supplementary Information for "Gene flow shapes a multi-locus host plant syndrome in checkerspot butterflies"

### Supplementary material

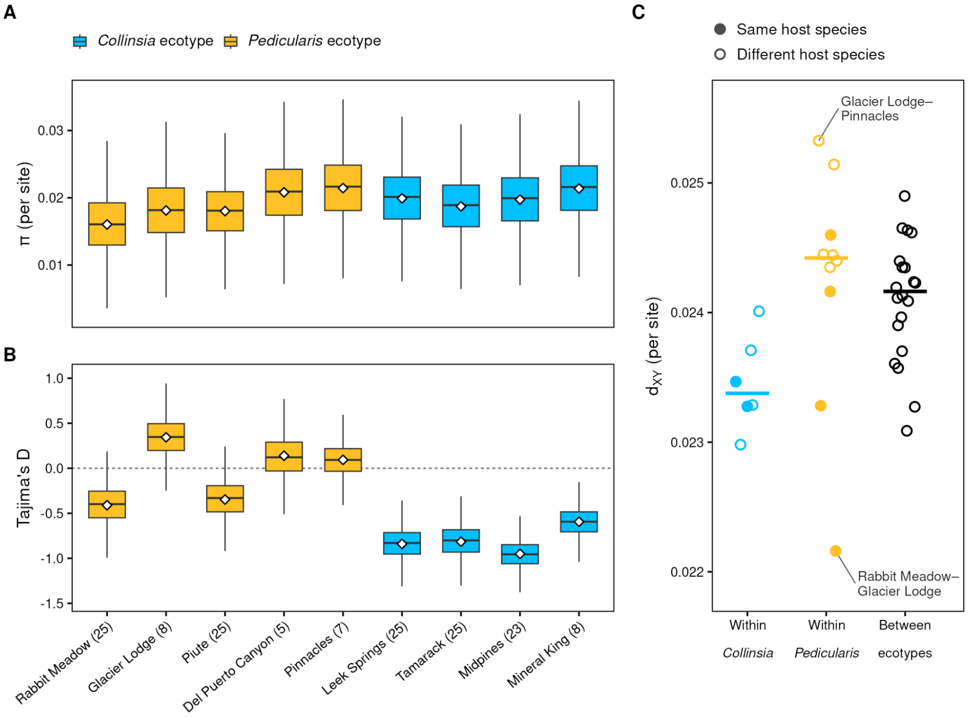



**Fig. S1. Genome-wide diversity and divergence of the nine populations, derived from ANGSD.** (A) Nucleotide diversity (π) and (B) Tajima’s D in 11,433 non-overlapping 50 kb autosomal windows per population (boxes, median and interquartile range; whiskers, 1.5 × the interquartile range, with windows beyond them not drawn; white diamonds, genome-wide values). Populations follow the tree in Fig. 4A, with the number of individuals in brackets; Tajima’s D depends on sample size, so compare populations of similar size. (C) Genome-wide dXY between pairs of populations within *Collinsia* (6 pairs), within *Pedicularis* (10) and between ecotypes (20); filled circles, pairs on the same host plant species; bars, medians. Blue, *Collinsia* ecotype; gold, *Pedicularis* ecotype; black, pairs between ecotypes. The Z chromosome is excluded.

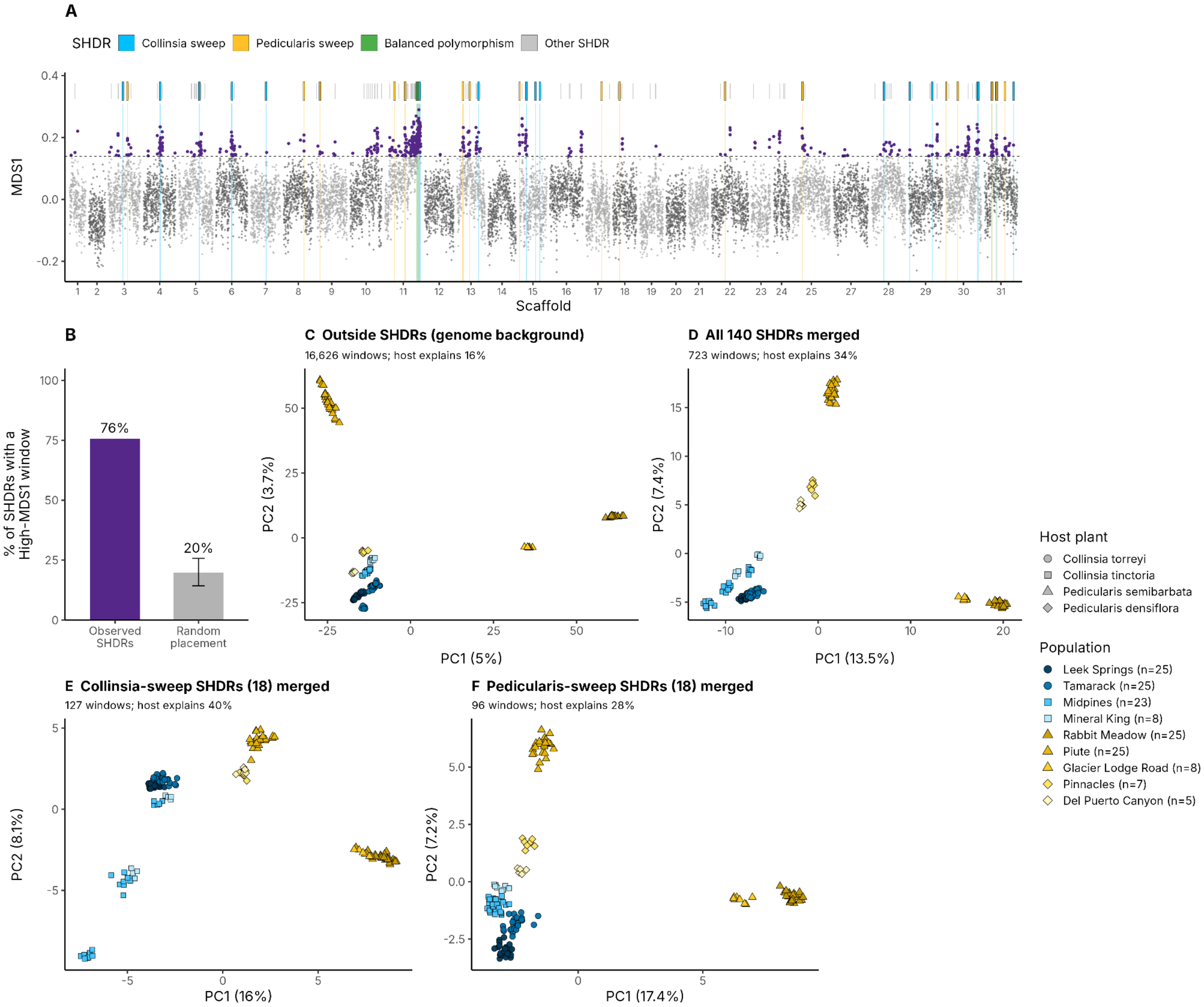


**Fig. S2. Local PCA finds the SHDRs, and at SHDRs individuals group by host ecotype.** (A) First MDS axis of the local PCA along the genome; each point is one window of 5,000 SNPs (17,349 windows, 151 individuals), scaffolds alternating dark and light grey. MDS1 is computed without population or host labels. Purple points are high-MDS1 windows, more than two standard deviations above the mean (dashed line). The top track shows SHDRs by class (*Collinsia* sweep blue, *Pedicularis* sweep yellow, maintained haplotypes green, other grey); SHDRs are drawn wider than their true size to be visible at genome scale. (B) Percentage of the 140 SHDRs that overlap at least one high-MDS1 window, compared with 1,000 random placements of the same SHDRs on their own scaffolds (error bar: 95% range). (C–F) Merged PCAs (rank-5 covariance matrices of all windows in a set summed, then analysed by PCA) of (C) the 16,626 windows outside SHDRs, (D) the 723 windows in the 140 SHDRs, (E) the 127 windows in the 18 *Collinsia*-sweep SHDRs and (F) the 96 windows in the 18 *Pedicularis*-sweep SHDRs. Shape shows host species and colour population. Subtitles give the percentage of variation among population means explained by host ecotype.

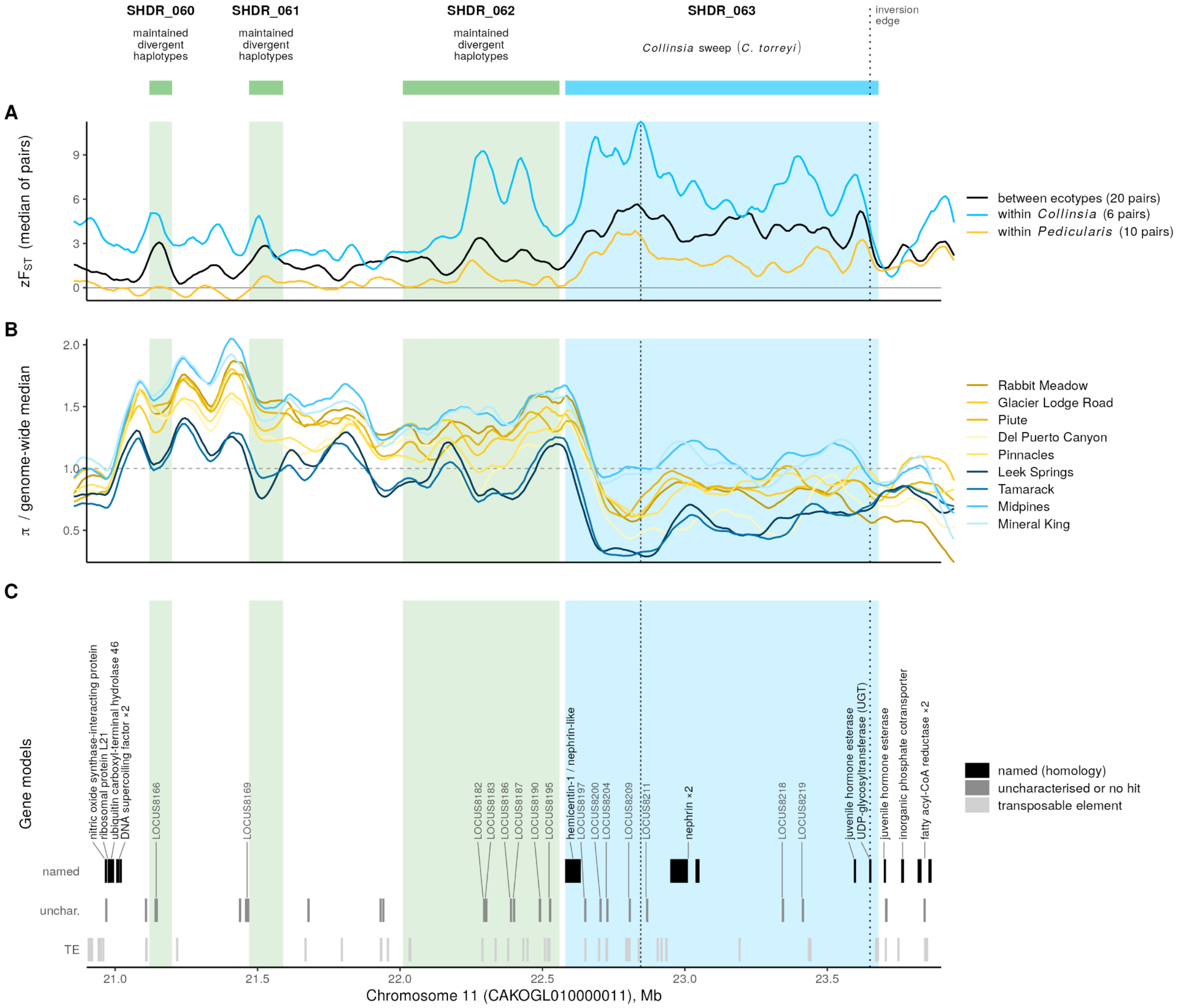



**Fig. S3. Differentiation, diversity and genes across SHDR_060–SHDR_063 on chromosome 11.** 20.9–23.9 Mb of CAKOGL010000011, inside the *C. tinctoria* inversion (18.4–23.65 Mb; Fig. S4) up to its right edge (dotted line). (A) zFst, median of the 20 between-ecotype population pairs (black), the 6 *Collinsia* pairs (blue) and the 10 *Pedicularis* pairs (gold). (B) π of each population over its genome-wide median. Windows of 50 kb (10-kb step), smoothed over 5 (A) or 11 (B) windows. (C) Gene models; names are based on homology to *Melitaea cinxia* and *Bombyx mori* proteins. Every named model is labelled, and so is every other model within the SHDRs that is not a transposable element (by locus tag); 12 of the 29 labelled models are fragments. Shading, SHDRs: green, maintained divergent haplotypes; blue, *Collinsia* sweep. SHDR_060–SHDR_062 lie in a block (about 21.0–22.7 Mb) where π is raised in the *Pedicularis*- and *C. tinctoria*-feeding populations but not in the *C. torreyi*-feeding populations. SHDR_063 is a sweep in the two *C. torreyi*-feeding populations; dashed line, its centre (about 22.85 Mb), where their π is lowest and their zFst with the *Pedicularis*-feeding populations highest. A juvenile hormone esterase and a UDP-glycosyltransferase lie next to each other at both edges of the inversion (18.36–18.37 and 23.59–23.65 Mb); duplicated copies at both ends may mark the breakpoints, a hypothesis we have not tested.

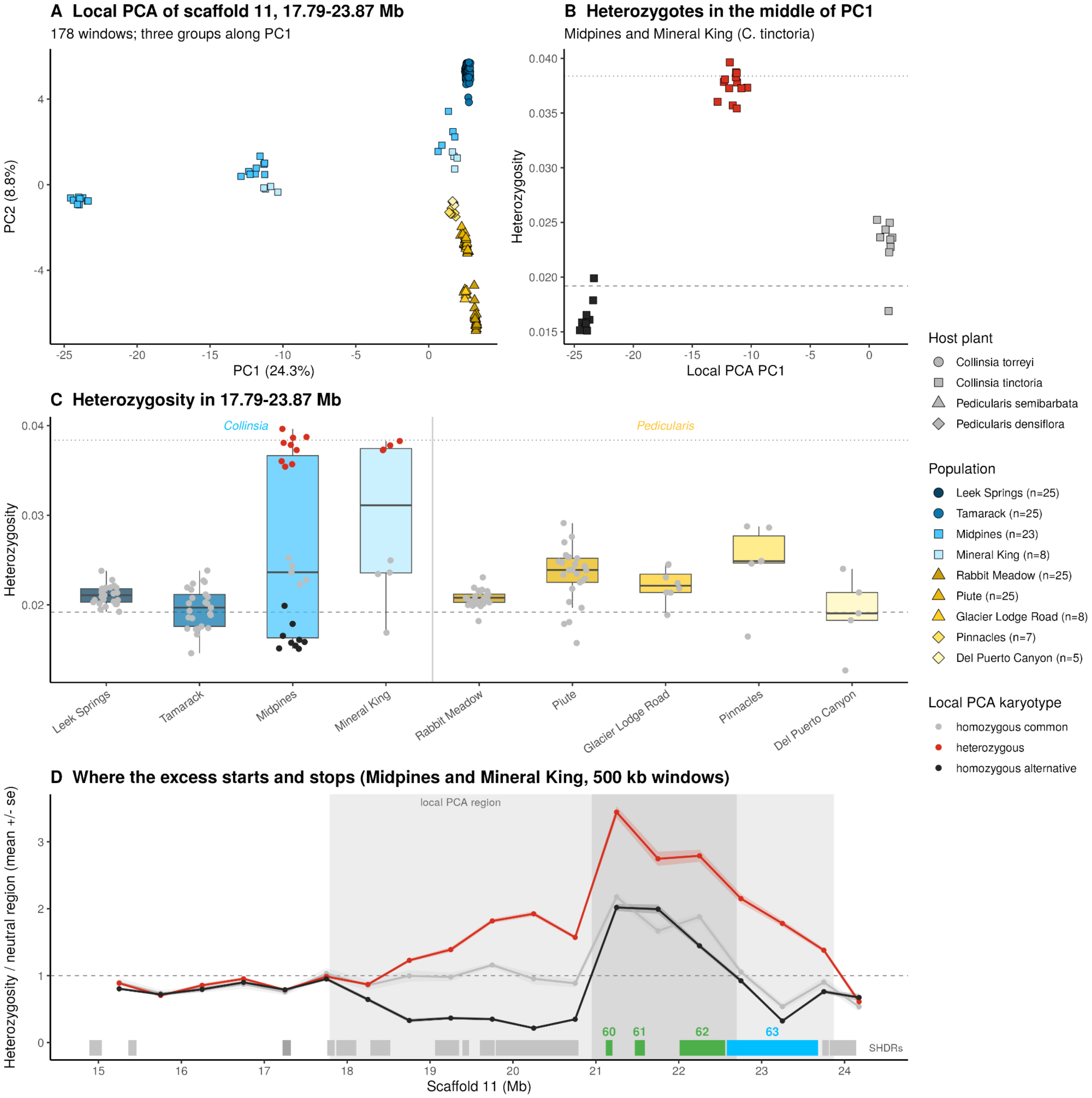


**Fig. S4. A putative inversion on chromosome 11 (CAKOGL010000011, local PCA region 17.79–23.87 Mb; windows that track the three groups span 18.4–23.65 Mb).** (A) Local PCA of the region (178 windows); only individuals of the two *C. tinctoria* populations (Midpines, Mineral King; squares) fall outside the right-hand group. Shape, host species; colour, population. (B) Heterozygosity in the region against PC1 in Midpines and Mineral King; the middle group (red) has about twice the heterozygosity of either outer group (black, grey). (C) Heterozygosity in the region per population, coloured by karyotype as in (B); dashed and dotted lines, one and two times the median heterozygosity of a neutral region on the same scaffold. (D) Heterozygosity in 500-kb windows relative to the neutral region (mean ± SE), by karyotype, in Midpines and Mineral King; light grey, local PCA region; dark grey, the 20.95–22.70 Mb block with raised heterozygosity in all karyotypes; bars below, SHDRs (green, maintained divergent haplotypes; blue, *Collinsia* sweep), labelled by number.

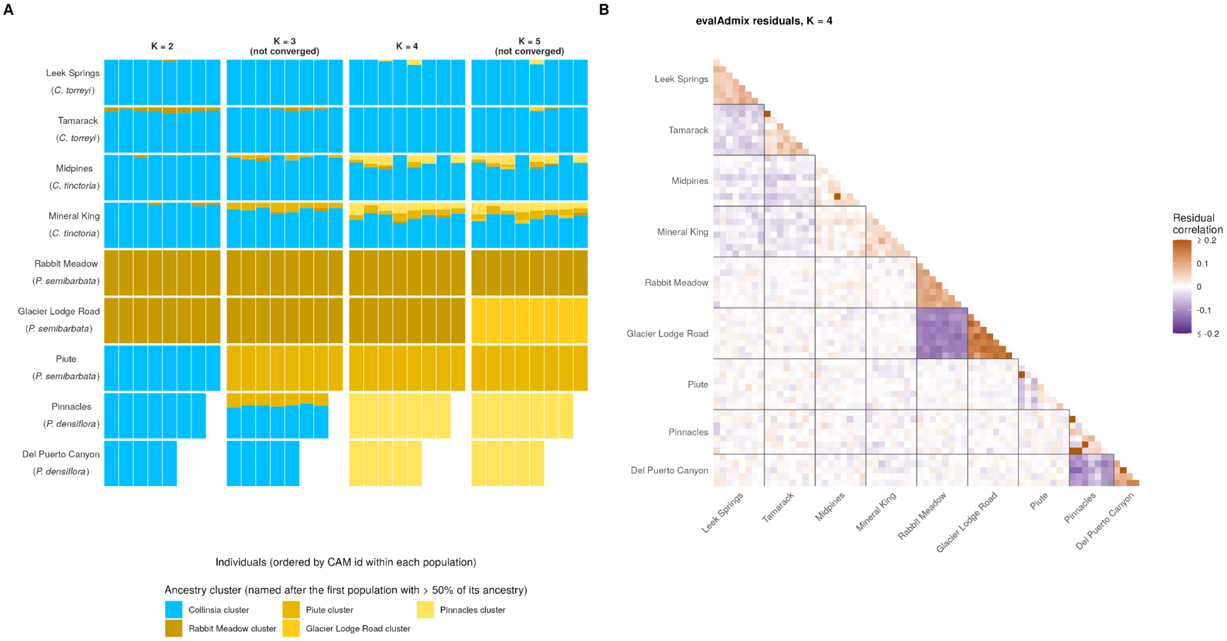


**Fig. S5. Genome-wide ancestry and fit of the admixture model.** (A) NGSadmix ancestry proportions of 68 individuals (at most 8 per population) at K = 2–5, best of 10 runs per K, from genotype likelihoods with SNPs thinned to one per 20 kb; one bar per individual, in rows by population with the host species in brackets. Clusters are named after the first population with more than 50% of its ancestry in them; K = 3 and K = 5 did not converge (fewer than 3 of 10 runs within 2 log-likelihood units of the best). (B) evalAdmix residual correlation between individuals at K = 4, the K shown in Fig. 4A; lower triangle, individuals in the order of A, lines between populations. Values near 0 indicate that the model fits; positive values within a population indicate structure that the K = 4 clusters do not capture. Values beyond ±0.2 (8 of 2,278 pairs) are shown at the end of the scale.

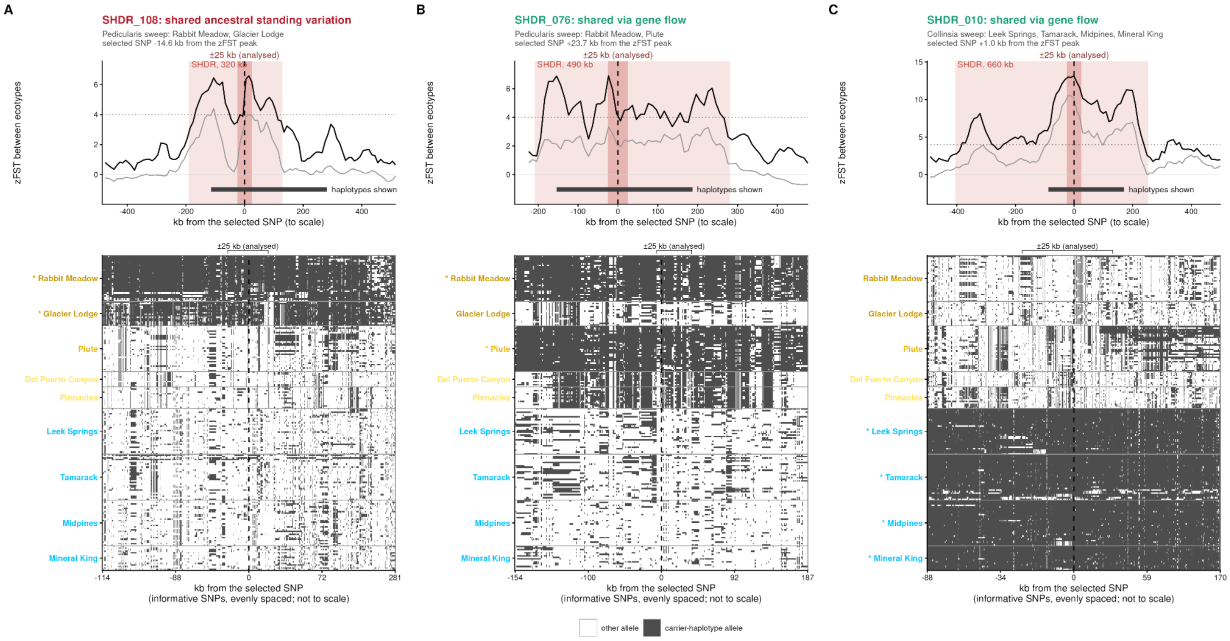


**Fig. S6. Differentiation between ecotypes and phased haplotypes at the three sweeps of Fig. 4B.** (A) SHDR_108, (B) SHDR_076 and (C) SHDR_010. Titles give the sweep-level result of the route test (Fig. 4C), the ecotype in which the sweep was called, the swept populations and the distance of the selected SNP from the zFst peak. Top: zFst between ecotypes across the phased region (sweep peak ± 500 kb, or to the end of the scaffold), drawn to scale in kb from the selected SNP. In 50 kb windows (10 kb steps), the black line is the highest zFst of the 20 between-ecotype population pairs (the statistic that defines the sweep peak) and the grey line is their median. Pale red, the SHDR; darker red, the selected SNP ± 25 kb, the region used for dA (Fig. 4C); dashed line, the selected SNP; dotted line, zFst = 4, the outlier threshold used to call SHDRs. Grey bar: the stretch covered by the haplotype columns below. Bottom: the phased haplotypes of Fig. 4B (up to 30 per population), grouped by population in the order of the tree in Fig. 4A; population names are coloured by their main NGSadmix ancestry cluster ($K = 4$), as in Fig. 4A, B, and an asterisk marks populations called swept. Columns are the selected SNP (dashed line) and the 550 (SHDR_108), 200 (SHDR_076) and 700 (SHDR_010) informative SNPs nearest it on each side (swept allele at least 0.5 more frequent in carriers from swept populations than in non-carriers from non-swept populations), evenly spaced in genomic order, so the axis is not to scale; ticks give kb from the selected SNP. The bracket marks the columns within 25 kb of the selected SNP; it is off-centre where informative SNPs are unevenly spread. Dark grey, allele on the carrier haplotype; white, the other allele. The selected SNP is the SNP within 25 kb of the peak with the largest difference in mean allele frequency between the swept populations and all other E. editha populations.

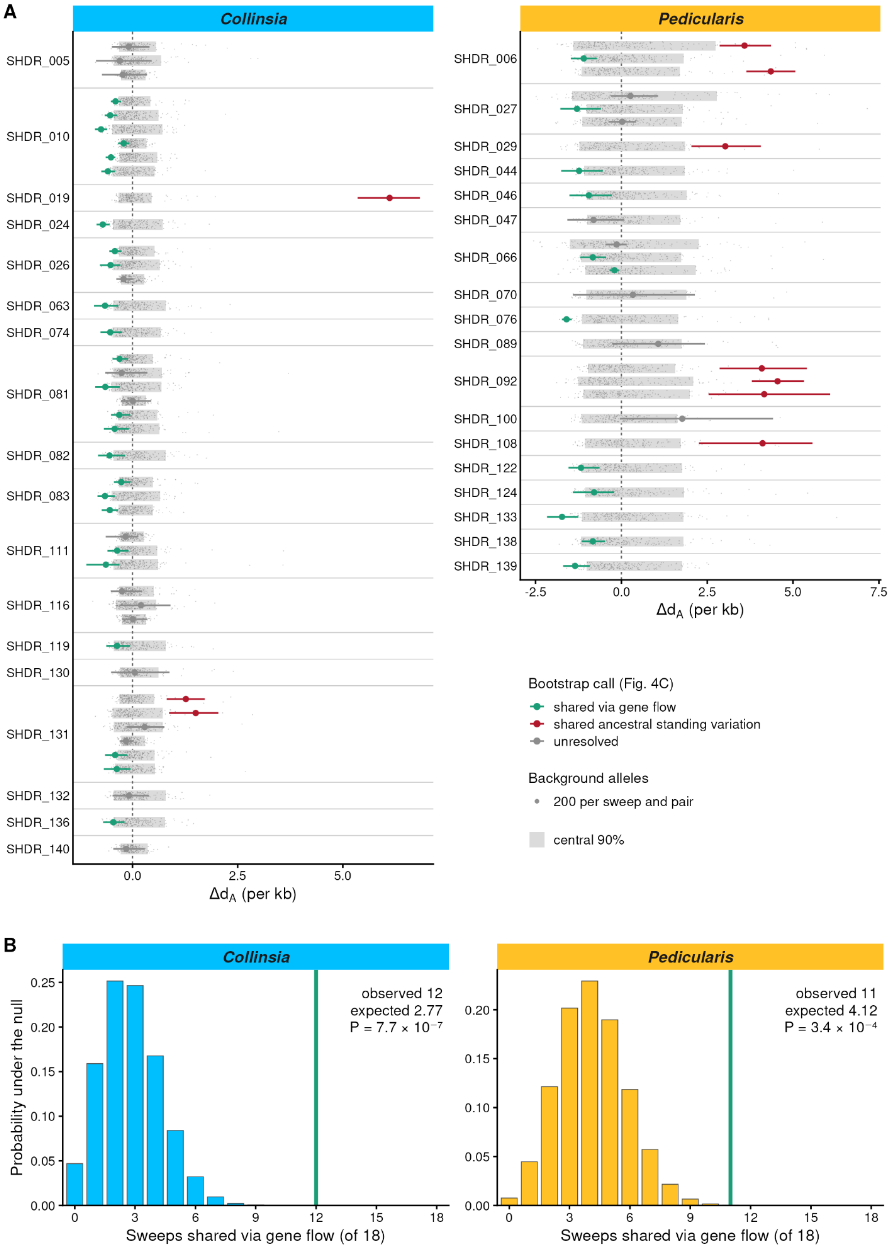


**Fig. S7. The route test at random alleles.** (A) ΔdA of the selected allele (point, with its 95% bootstrap interval) for every pair of swept populations (one line per pair), grouped by sweep, for *Collinsia* (left) and *Pedicularis* (right), coloured by the pair's bootstrap call as in Fig. 4C (green, shared via gene flow; red, shared ancestral standing variation; grey, unresolved). Grey points show the ΔdA of 200 background alleles for the same sweep and pair, each near the centre of a random 1 Mb window at least 500 kb from any SHDR and within 0.10 of the selected allele's frequency in the swept populations; light grey box, their central 90%; dashed line, ΔdA = 0. ΔdA is the net divergence (dA = dXY − mean within-population π) of haplotypes carrying the allele minus that of the background genome (the 200 windows; for each background allele, the other 199). (B) Probability of the number of sweeps per ecotype called shared via gene flow (including sweeps with both routes) given the fraction of each sweep's background alleles called so (Poisson-binomial distribution); green line, observed number; P, probability of at least the observed number.

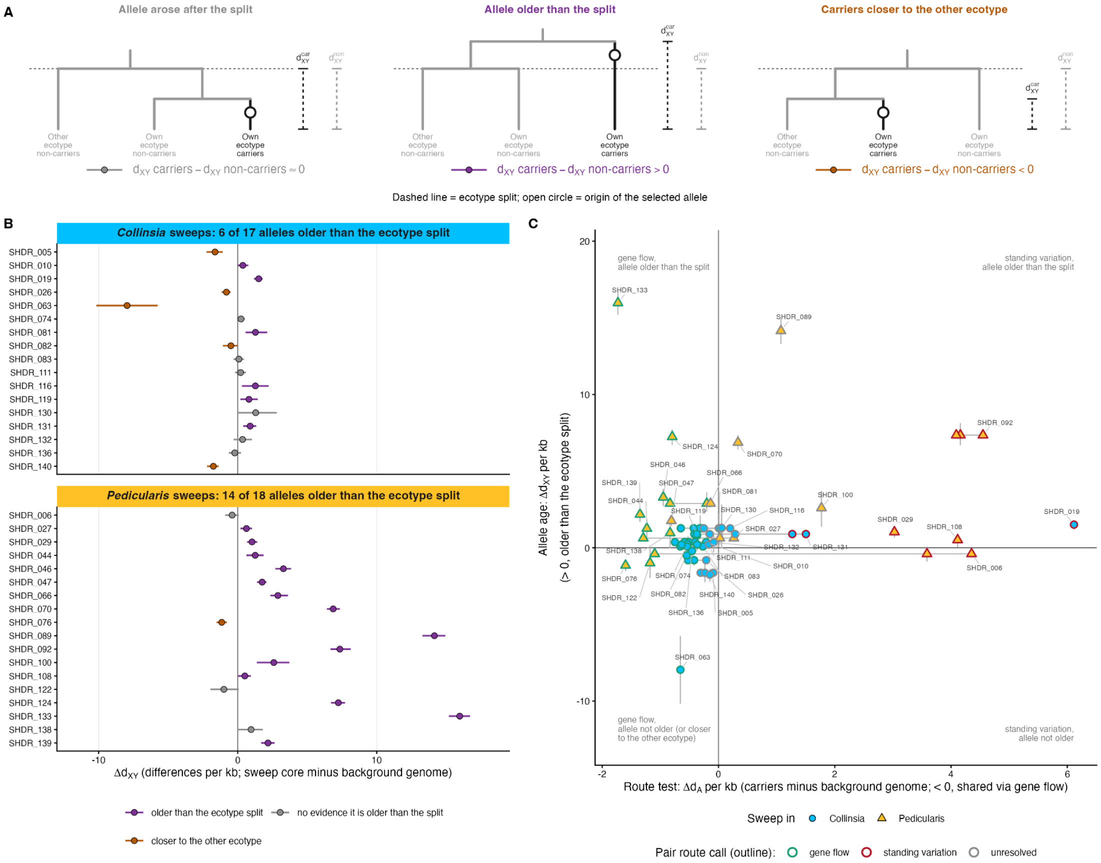



**Fig. S8. Divergence of carrier haplotypes from the other ecotype.** (A) Expected genealogies at a sweep for carrier haplotypes from the swept populations (own-ecotype carrier haplotypes, black), non-carrier haplotypes of the same ecotype and non-carrier haplotypes of the other ecotype (grey); dashed line, ecotype split; open circle, origin of the selected allele; brackets, dXYcar and dXYnon, the divergence of own-ecotype carrier and non-carrier haplotypes from the other ecotype; not to scale; title and label coloured as the matching result in B. The difference dXYcar − dXYnon is close to 0 if the allele arose after the split, above 0 if it is older than the split or if the region has exchanged less between ecotypes than the rest of the genome, and below 0 if carrier haplotypes are closer to the other ecotype than non-carrier haplotypes of their own ecotype are (for example, if the haplotype was shared with the other ecotype). (B) ΔdXY for each sweep (dXYcar − dXYnon within 25 kb of the selected SNP minus the same difference for the same individuals' haplotypes in the background windows, 200 random 1 Mb windows without SHDRs; differences per kb of callable sites), with 95% intervals from 500 bootstrap replicates resampling individuals within populations, for sweeps called in *Collinsia* (17; SHDR_024 had too few haplotypes to test) and *Pedicularis* (18). Purple, more diverged from the other ecotype (lower limit above 0); orange, closer to the other ecotype (upper limit below 0); grey, no difference. (C) ΔdA against ΔdXY for the 35 sweeps with both estimates: x, ΔdA of each pair of swept populations of the same ecotype (Fig. 4C; carrier haplotypes minus the background windows, per kb; below 0, shared via gene flow); y, the sweep's ΔdXY from B, with its 95% interval drawn at the median of its pairs. Pairs of one sweep lie on one horizontal line, labelled with the SHDR. Symbols as in Fig. 4C: fill and shape, ecotype; outline, the pair's call (green, shared via gene flow; red, shared ancestral standing variation; grey, unresolved). Both estimates use the same core and background windows, so the two axes are not independent.

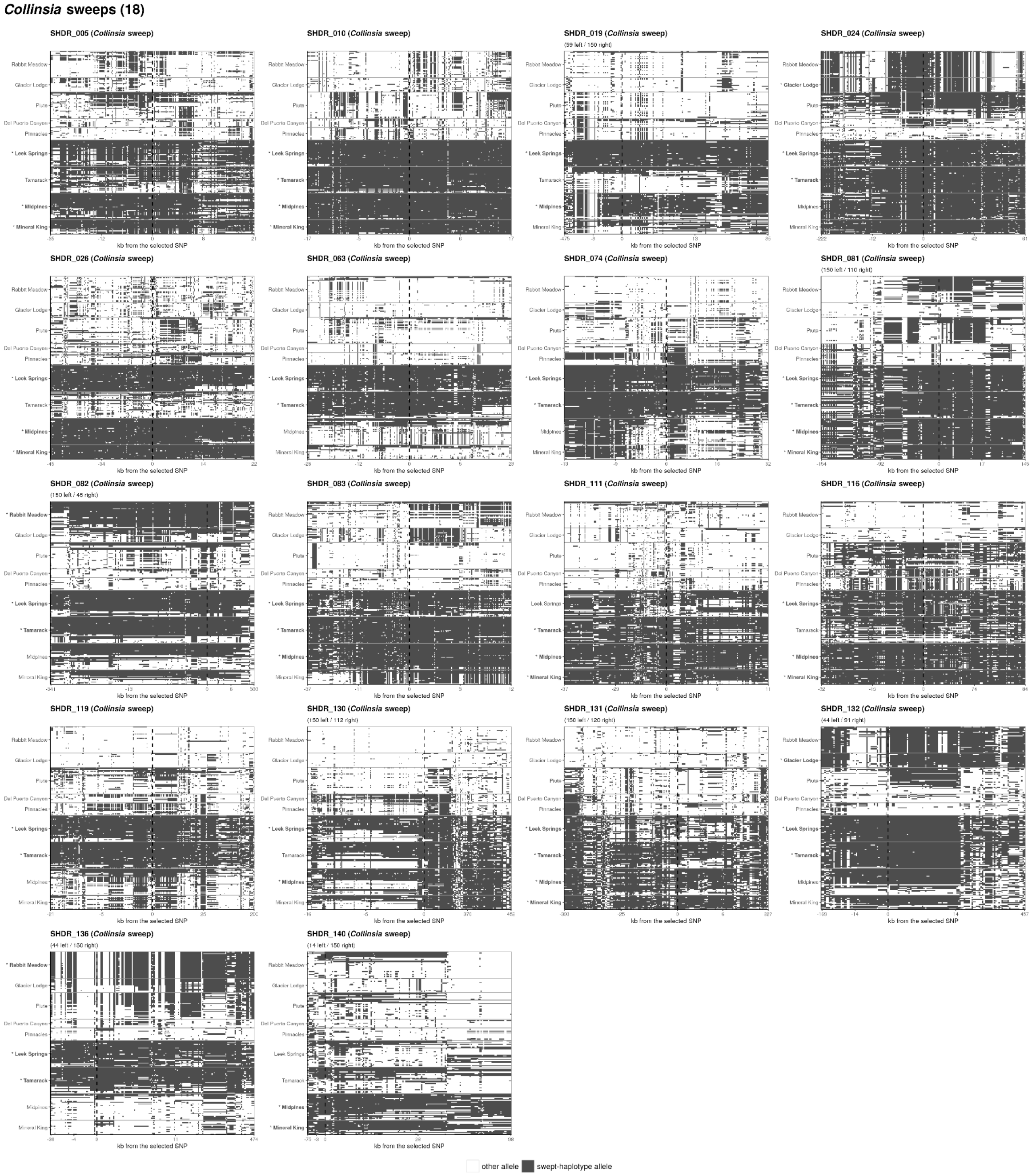


**Fig. S9. Phased haplotypes at the 18 repeated *Collinsia* sweeps.** Drawn as in Fig. 4B, one panel per sweep in SHDR order: rows are phased haplotypes (up to 30 per population), grouped by population in the order of the tree in Fig. 4A; * and bold, populations called swept at that sweep. Columns are the selected SNP (dashed line) and the 150 informative SNPs nearest it on each side (swept allele at least 0.5 more frequent in carriers from swept populations than in non-carriers from non-swept populations), searched within 500 kb of the sweep peak and evenly spaced in genomic order; ticks give kb from the selected SNP, so the axis is not to scale, and where a side has fewer than 150 informative SNPs all are shown (numbers left / right under the title). Dark grey, allele on the swept haplotype; white, the other allele.

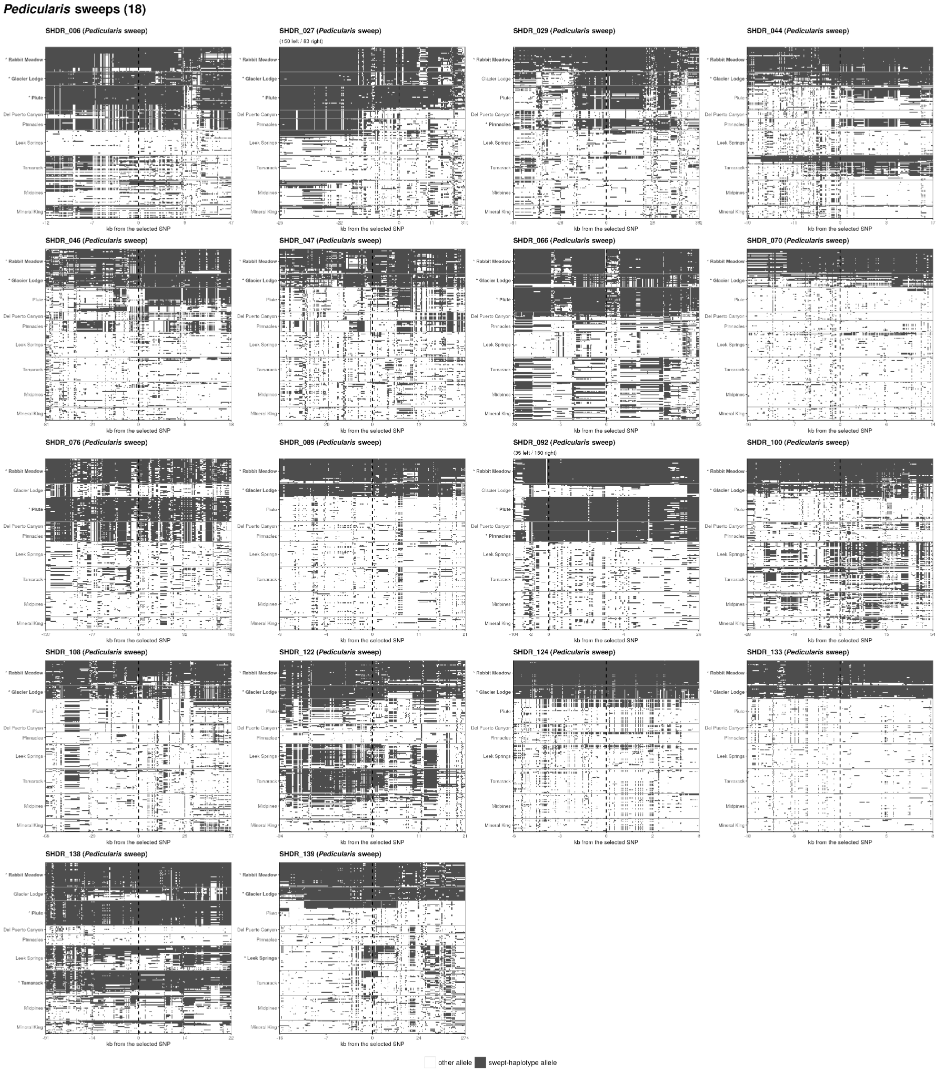


**Fig. S10. Phased haplotypes at the 18 repeated *Pedicularis* sweeps.** Drawn as in Fig. 4B, one panel per sweep in SHDR order: rows are phased haplotypes (up to 30 per population), grouped by population in the order of the tree in Fig. 4A; * and bold, populations called swept at that sweep. Columns are the selected SNP (dashed line) and the 150 informative SNPs nearest it on each side (swept allele at least 0.5 more frequent in carriers from swept populations than in non-carriers from non-swept populations), searched within 500 kb of the sweep peak and evenly spaced in genomic order; ticks give kb from the selected SNP, so the axis is not to scale, and where a side has fewer than 150 informative SNPs all are shown (numbers left / right under the title). Dark grey, allele on the swept haplotype; white, the other allele.

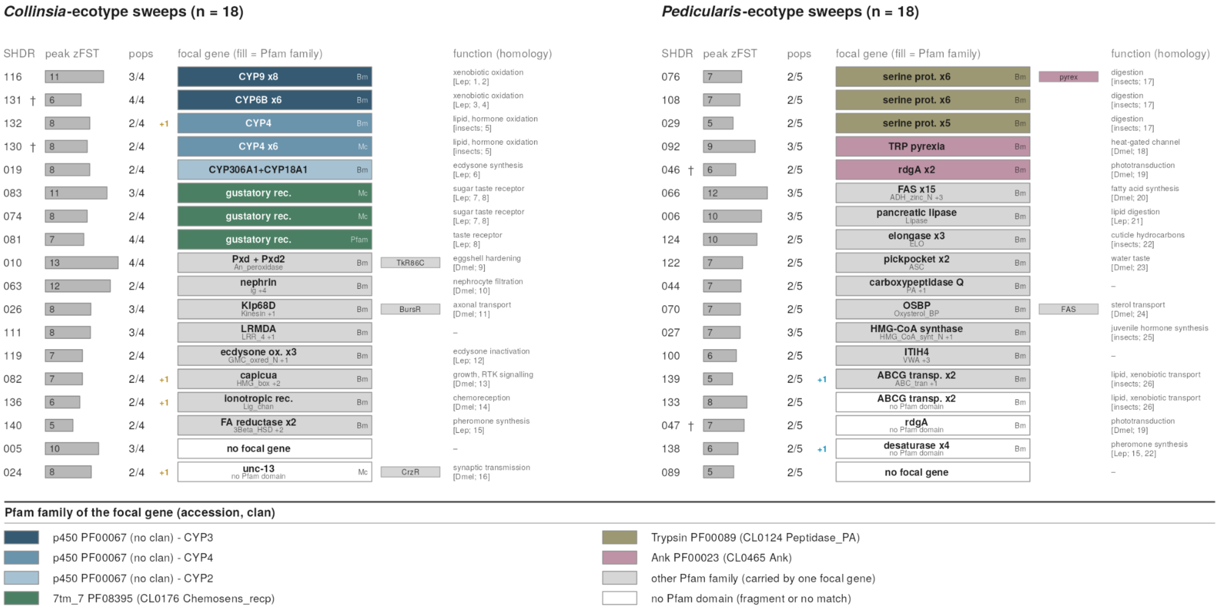


**Fig. S11. The focal gene of each sweep SHDR.** One row per sweep SHDR (18 per ecotype), with its peak between-ecotype zFst, the number of swept populations of its own ecotype (+n, swept populations of the other ecotype) and its focal gene, the informative, non-TE gene closest to the zFst peak. Fill gives the Pfam family of the focal gene: families carried by at least two focal genes have their own colour (P450s shaded by CYP clan), grey marks a family carried by one focal gene (domains below the name) and white no Pfam domain; xn, copies of the family in the SHDR; Bm, Mc or Pfam, source of the gene name (*Bombyx mori* or *Melitaea cinxia* BLAST hit, or Pfam domain). Small tags, other genes of a curated family in the same SHDR. †, adjacent sweep SHDRs merged in the enrichment check. Function, homology-based role of the family (Lep, shown in Lepidoptera; insects, from reviews of insects; Dmel, *Drosophila melanogaster* only), with the numbers of its references: 1, Shi et al. 2023; 2, Zuo et al. 2021; 3, Li et al. 2003; 4, Katsavou et al. 2022; 5, Dermauw et al. 2020; 6, Niwa et al. 2004; 7, Sato et al. 2011; 8, Sato 2024; 9, Konstandi et al. 2005; 10, Weavers et al. 2009; 11, Ray et al. 1999; 12, Takeuchi et al. 2001; 13, Tseng et al. 2007; 14, Benton et al. 2009; 15, Liénard et al. 2014; 16, Aravamudan et al. 1999; 17, Zhu-Salzman and Zeng 2015; 18, Lee et al. 2005; 19, Masai et al. 1993; 20, Wicker-Thomas et al. 2015; 21, Christeller et al. 2010; 22, Holze et al. 2021; 23, Cameron et al. 2010; 24, Ma et al. 2010; 25, Bellés et al. 2005; 26, Dermauw and Van Leeuwen 2014.

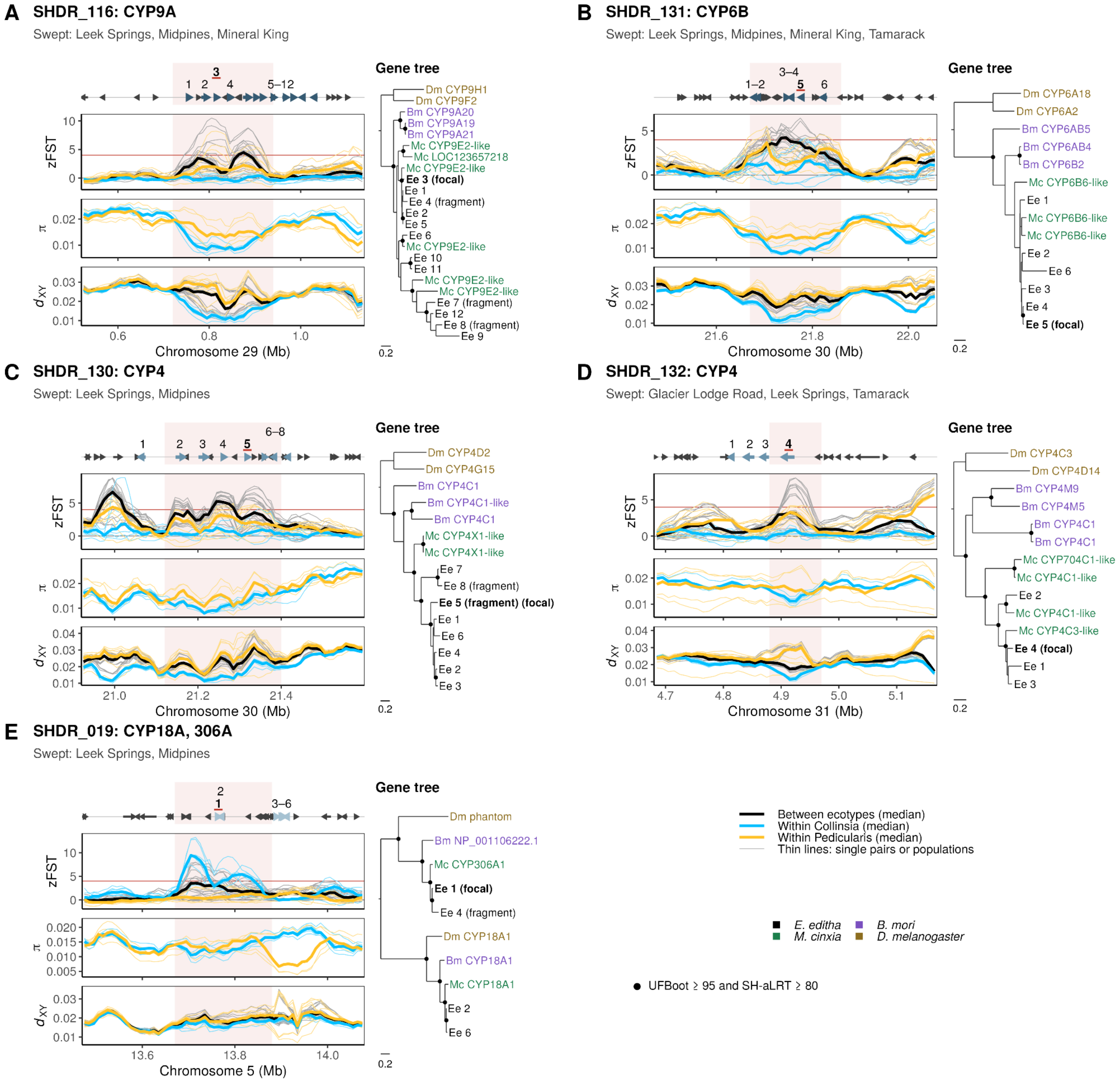


**Fig. S12. The five *Collinsia* sweeps whose focal gene is a cytochrome P450.** (A) SHDR_116, (B) SHDR_131, (C) SHDR_130, (D) SHDR_132 and (E) SHDR_019, with 200-kb flanks (SHDR in pale red); titles give the P450s and the swept populations. Tracks show gene models (P450s coloured by CYP clan and numbered; focal gene marked by a red tick), zFst, π and dXY; thin lines are single population pairs or populations, and thick lines medians (between ecotypes black, *Collinsia* blue, *Pedicularis* yellow); red line, zFst outlier cutoff. Right, maximum-likelihood trees of the locus P450s (Ee, numbered as in the gene track) with *Melitaea cinxia* (Mc), *Bombyx mori* (Bm) and *Drosophila melanogaster* (Dm) homologues, rooted on *D. melanogaster* (E, midpoint rooted); dots, nodes with UFBoot ≥ 95 and SH-aLRT ≥ 80.

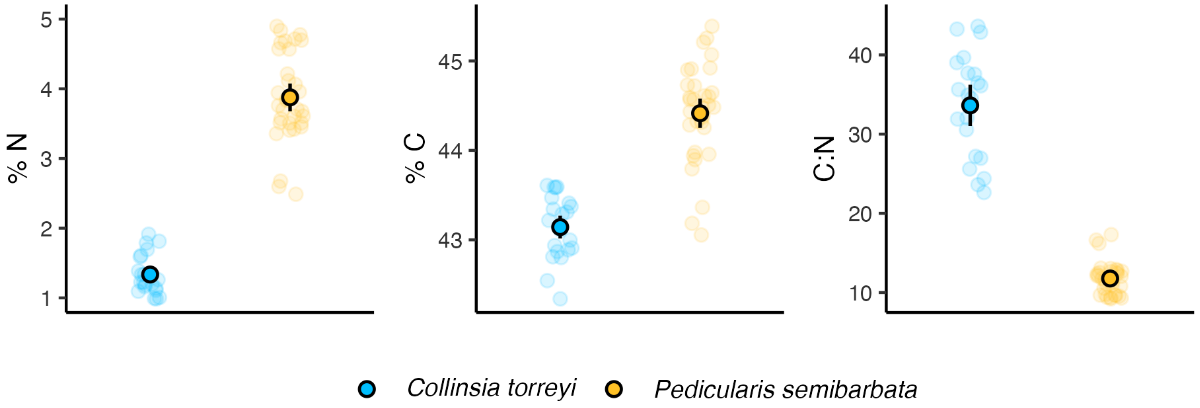


**Fig. S13. Nitrogen and carbon content (% of dry weight) as well as carbon:nitrogen ratio in *Collinsia torreyi* and *Pedicularis semibarbata* from Rabbit Meadow, Piute, and Tamarack.** Outlined points show mean values, transparent points raw data and lines standard errors.

**Table S1. Host-associated traits that differ between *Collinsia*- and *Pedicularis*-adapted populations of *Euphydryas editha*, as illustrated in Figure 1A.** Traits are listed in the order shown in the figure. Values are population means from Singer & McBride (2010), comparing *C. torreyi*-feeding populations (Leek Spring, Tamarack Ridge; clutch size also Snowman Summit) with *P. semibarbata*-feeding populations (Rabbit Meadow/Colony Meadow, Piute Mountain; clutch size also Big Meadows, Mount Tallac). Clutch size ranges are from McBride & Singer (2010). Evidence for hybrids refers to field experiments with between-ecotype hybrids in McBride & Singer (2010).

**References:** 1, Singer & McBride 2010; 2, McBride & Singer 2010; 3, Mackay 1985; 4, Parmesan et al. 1995; 5, Singer et al. 1988; 6, Singer & Parmesan 1993; 7, Singer & Thomas 1996; 8, Singer & McBride 2012; 9, Moore 1989; 10, Singer 1986; 11, Rausher 1982; 12, Singer 1971; 13, Singer 1983; 14, Bennett et al. 2015.

| Life stage | Trait | *Collinsia* ecotype | *Pedicularis* ecotype | Measure and key result | Evidence that the difference is not plastic / genetic basis | References |
| --- | --- | --- | --- | --- | --- | --- |
| Larva | Larval performance | On *C. torreyi*: good (fastest growth, 2.3–2.4 mg at 10 d; 57–64% survival). On *P. semibarbata*: poor (6–11% survival; 0.6–0.7 mg)[1].<br>4-day survival on *C. tinctoria*: 81%; on *P. densiflora*: 65%[11] | On *P. semibarbata*: good (80–86% survival; 1.3–1.4 mg). On *C. torreyi*: moderate (survival similar, 58–68%, but slower growth, 1.4–1.7 mg)[1].<br>4-day survival on *P. densiflora*: 88%; on *C. tinctoria*: 69%[11] | Neonates reared on cut host stems for 10 days; effect of traditional host on survival on *P. semibarbata* and on growth on both hosts, $P < 0.0001$[1].<br>Indian Flat vs Del Puerto Canyon neonates on both hosts, 4 days[11] | Hybrid larvae intermediate; hybrid growth deficit on *P. semibarbata* absent on a third host (extrinsic, not intrinsic, cost)[2].<br>Common laboratory conditions; same pattern in third instars[11] | 1, 2, 11 |
| Larva | Larval foraging height | High on the plant (8.2–8.5 cm)[1] | Low on the plant (3.6–6.3 cm)[1] | Height of first-instar larvae on *C. torreyi* stems after 2–3 days; $P = 0.003$ ($P < 0.0001$ relative to plant height)[1] | *Pedicularis*-adapted larvae also fed low when placed on *C. torreyi*[1]; hybrids intermediate[2] | Singer & McBride 2010; McBride & Singer 2010 |
| Adult female | Alighting bias (probably visual cues) | First landings mostly on *C. torreyi*[1] | First landings mostly on *P. semibarbata*[1,3] | First host landed on by searching females released at a common site; Fisher's exact $P = 0.01$ (Rabbit Meadow vs Tamarack only)[1] | Bias did not differ between naive and experienced females[4] | 1, 3, 4 |
| Adult female | Preference for host species (chemical cues, after landing) | Strong preference for *C. torreyi*[1].<br>*C. tinctoria: strong (Indian Flat[12,13], Mud Creek[12])* | Moderate, variable preference for *P. semibarbata*; some females without preference[1].<br>*P. densiflora*: weak at Del Puerto Canyon[12], strong at Pozo[13] | Staged encounters with both hosts, $P < 0.0001$; same preferences for leaf extracts on filter paper ($P = 0.0003$)[1]. Laboratory trials and field egg-mass counts[12]; field preference tests[13] | Heritable within[5,7] and between[6] populations; not changed by experience[10]; hybrids intermediate[2] | 1, 2, 5, 6, 7, 10, 12, 13 |
| Adult female | Preference within *C. torreyi* (host phenology). Both ecotypes were offered *C. torreyi*, | Prefers young, blooming plants (12 of 12 females)[1] | Prefers older, post-blooming plants (10 of 12 females)[1] | Choice between bunches of blooming and post-blooming *C. torreyi*; Fisher's exact $P = 0.0001$ (Rabbit | Hybrid females preferred budding or blooming plants[2] | 1, 2, 8 |

| | | | | | | |
| --- | --- | --- | --- | --- | --- | --- |
| | which *Pedicularis* adapted females may accept once motivated[1]. Collinsia can senesce before larvae reach diapause, favouring young plants[8] | | | Meadow vs Tamarack only)[1] | | |
| Adult female | Oviposition site height (probably geotaxis) | High on the plant (4.8–5.1 cm)[1].<br>*C. tinctoria*: high (inflorescence or top leaves; not quantified)[12] | Close to the ground (0.3–0.6 cm)[1].<br>*P. densiflora*: 5.0 cm at Pozo[14] | Height of natural egg clutches on the traditional host; $P < 0.0001$[1] | *Pedicularis*-adapted females laid equally low on *C. torreyi*(0.58 vs 0.56 cm)[1]; hybrids intermediate[2] | 1, 2, 12, 14 |
| Adult female | Clutch size | Small (5–7 eggs per clutch; range 1–20)[1] | Large (39–51 eggs per clutch; range 30–100)[1] | Natural clutches in seven populations; $P < 0.0001$. Daily fecundity did not differ (62 vs 49 eggs per day)[1] | Difference maintained in captivity[1]; *Pedicularis*-adapted females laid large clutches on *C. torreyi* too[9,10]; hybrids intermediate[2] | 1, 2, 9, 10 |

**Table S2. The 36 SHDRs with a sweep signature (18 *Collinsia*, 18 *Pedicularis*), ordered by ecotype and genomic position.** Swept populations had both minimum π and minimum Tajima's D below the 10th percentile of their size-matched null; a sweep required at least two such populations in one ecotype and low minimum π in fewer than two populations of the other. Max zFst is the highest window zFst in any single comparison. High dXY is the fraction of the 20 between-ecotype pairs whose maximum dXY in the SHDR exceeded the 90th percentile of its null.

| SHDR | Chr | Position (Mb) | Length (kb) | Swept ecotype | Swept populations | Host species carrying the sweep | Max zFst | High dXY (fraction of pairs) | Notes |
|---|---|---|---|---|---|---|---|---|---|
| SHDR_005 | 3 | 9.69–9.92 | 230 | Collinsia | Leek Springs, Midpines, Mineral King | both (*C. torreyi*, *C. tinctoria*) | 9.6 | 0.05 | |
| SHDR_010 | 4 | 10.70–11.36 | 660 | Collinsia | Leek Springs, Tamarack, Midpines, Mineral King | both (*C. torreyi*, *C. tinctoria*) | 13.1 | 0.00 | |
| SHDR_019 | 5 | 13.67–13.88 | 210 | Collinsia | Leek Springs, Midpines | both (*C. torreyi*, *C. tinctoria*) | 8.0 | 0.00 | |
| SHDR_024 | 6 | 10.29–11.03 | 740 | Collinsia | Leek Springs, Tamarack | *C. torreyi* only | 8.3 | 0.15 | sweep signal also in Glacier Lodge Road (other ecotype) |
| SHDR_026 | 7 | 10.08–10.33 | 250 | Collinsia | Leek Springs, Midpines, Mineral King | both (*C. torreyi*, *C. tinctoria*) | 8.2 | 0.00 | |
| SHDR_063 | 11 | 22.58–23.68 | 1100 | Collinsia | Leek Springs, Tamarack | *C. torreyi* only | 11.7 | 1.00 | also met: diversity peak, maintained haplotypes |
| SHDR_074 | 13 | 14.35–14.56 | 210 | Collinsia | Leek Springs, Tamarack | *C. torreyi* only | 7.6 | 0.20 | |
| SHDR_081 | 15 | 4.86–4.99 | 130 | Collinsia | Leek Springs, Tamarack, Midpines, Mineral King | both (*C. torreyi*, *C. tinctoria*) | 6.9 | 0.30 | |
| SHDR_082 | 15 | 10.90–10.98 | 80 | Collinsia | Leek Springs, Tamarack | *C. torreyi* only | 6.7 | 0.00 | sweep signal also in Rabbit Meadow (other ecotype) |
| SHDR_083 | 15 | 13.80–13.96 | 160 | Collinsia | Leek Springs, Tamarack, Midpines | both (*C. torreyi*, *C. tinctoria*) | 11.1 | 0.00 | |
| SHDR_111 | 28 | 8.09–8.29 | 200 | Collinsia | Tamarack, Midpines, Mineral King | both (*C. torreyi*, *C. tinctoria*) | 8.1 | 0.00 | |

| | | | | | | | | | |
|---|---|---|---|---|---|---|---|---|---|
| SHDR_116 | 29 | 0.72–0.94 | 220 | Collinsia | Leek Springs, Midpines, Mineral King | both (*C. torreyi*, *C. tinctoria*) | 10.5 | 0.00 | |
| SHDR_119 | 29 | 15.70–15.83 | 130 | Collinsia | Leek Springs, Tamarack | *C. torreyi* only | 6.7 | 0.00 | |
| SHDR_130 | 30 | 21.12–21.40 | 280 | Collinsia | Leek Springs, Midpines | both (*C. torreyi*, *C. tinctoria*) | 7.6 | 0.40 | |
| SHDR_131 | 30 | 21.67–21.86 | 190 | Collinsia | Leek Springs, Tamarack, Midpines, Mineral King | both (*C. torreyi*, *C. tinctoria*) | 6.5 | 0.00 | |
| SHDR_132 | 31 | 4.88–4.97 | 90 | Collinsia | Leek Springs, Tamarack | *C. torreyi* only | 8.0 | 0.05 | sweep signal also in Glacier Lodge Road (other ecotype) |
| SHDR_136 | 31 | 7.88–8.10 | 220 | Collinsia | Leek Springs, Tamarack | *C. torreyi* only | 6.2 | 0.15 | sweep signal also in Rabbit Meadow (other ecotype) |
| SHDR_140 | 31 | 19.43–19.57 | 140 | Collinsia | Midpines, Mineral King | *C. tinctoria* only | 5.0 | 0.00 | |
| SHDR_006 | 3 | 12.70–12.98 | 280 | Pedicularis | Rabbit Meadow, Piute, Glacier Lodge Road | *P. semibarbata* only | 10.5 | 1.00 | |
| SHDR_027 | 8 | 13.65–13.79 | 140 | Pedicularis | Rabbit Meadow, Piute, Glacier Lodge Road | *P. semibarbata* only | 6.6 | 0.00 | |
| SHDR_029 | 9 | 2.35–2.47 | 120 | Pedicularis | Rabbit Meadow, Pinnacles | both (*P. semibarbata*, *P. densiflora*) | 5.3 | 0.60 | |
| SHDR_044 | 11 | 6.32–6.44 | 120 | Pedicularis | Rabbit Meadow, Glacier Lodge Road | *P. semibarbata* only | 6.8 | 0.70 | |
| SHDR_046 | 11 | 13.25–13.40 | 150 | Pedicularis | Rabbit Meadow, Glacier Lodge Road | *P. semibarbata* only | 5.8 | 0.00 | |
| SHDR_047 | 11 | 13.42–13.66 | 240 | Pedicularis | Rabbit Meadow, Glacier Lodge Road | *P. semibarbata* only | 7.3 | 0.00 | |
| SHDR_066 | 13 | 3.64–4.58 | 940 | Pedicularis | Rabbit Meadow, Piute, Glacier Lodge Road | *P. semibarbata* only | 11.5 | 0.20 | |
| SHDR_070 | 13 | 8.43–8.79 | 360 | Pedicularis | Rabbit Meadow, Glacier Lodge Road | *P. semibarbata* only | 6.7 | 0.00 | |

| | | | | | | | | | |
|---|---|---|---|---|---|---|---|---|---|
| SHDR_076 | 15 | 0.05–0.54 | 490 | Pedicularis | Rabbit Meadow, Piute | *P. semibarbata* only | 6.9 | 0.05 | |
| SHDR_089 | 17 | 10.30–10.43 | 130 | Pedicularis | Rabbit Meadow, Glacier Lodge Road | *P. semibarbata* only | 5.5 | 0.40 | |
| SHDR_092 | 18 | 4.39–4.52 | 130 | Pedicularis | Rabbit Meadow, Piute, Pinnacles | both (*P. semibarbata*, *P. densiflora*) | 9.3 | 0.80 | |
| SHDR_100 | 22 | 8.91–9.17 | 260 | Pedicularis | Rabbit Meadow, Glacier Lodge Road | *P. semibarbata* only | 5.9 | 0.00 | |
| SHDR_108 | 25 | 6.45–6.77 | 320 | Pedicularis | Rabbit Meadow, Glacier Lodge Road | *P. semibarbata* only | 6.6 | 0.00 | |
| SHDR_122 | 30 | 0.12–0.31 | 190 | Pedicularis | Rabbit Meadow, Glacier Lodge Road | *P. semibarbata* only | 7.1 | 0.70 | |
| SHDR_124 | 30 | 7.89–8.19 | 300 | Pedicularis | Rabbit Meadow, Glacier Lodge Road | *P. semibarbata* only | 9.7 | 0.00 | |
| SHDR_133 | 31 | 5.06–5.22 | 160 | Pedicularis | Rabbit Meadow, Glacier Lodge Road | *P. semibarbata* only | 7.8 | 0.40 | |
| SHDR_138 | 31 | 8.34–8.47 | 130 | Pedicularis | Rabbit Meadow, Piute | *P. semibarbata* only | 6.2 | 0.00 | sweep signal also in Tamarack (other ecotype) |
| SHDR_139 | 31 | 13.73–13.87 | 140 | Pedicularis | Rabbit Meadow, Glacier Lodge Road | *P. semibarbata* only | 5.2 | 0.00 | sweep signal also in Leek Springs (other ecotype) |

**Table S3. Focal gene of each sweep SHDR.** Contig: SHDR, contig accession (CAKOGL01) and SHDR span; Peak zFst, maximum zFst in the SHDR; Populations swept, populations in which the SHDR was classified as a sweep; Genes, protein-coding genes in the SHDR; Focal gene, the retained (named, non-TE) gene nearest the zFst peak (EEDITHA_ prefix omitted); Product, name from the best *B. mori* or *M. cinxia* hit, or the Pfam domain when there was none; Short name, as in Figure 5; Distance, from the zFst peak to the gene (0 when the peak lies within it); GO terms, number of GO terms transferred to the gene; Function, documented role of the gene or its family (Lep, shown in Lepidoptera; insects, from reviews of insects; Dmel, *Drosophila melanogaster* only) with reference numbers as in Fig. S11; –, none found. SHDR_005 and SHDR_089 have no focal gene.

| SHDR | Contig: SHDR (Mb) | Peak zFst | Populations swept | Genes | Focal gene | Product | Short name | Distance (kb) | GO terms | Function |
| --- | --- | --- | --- | --- | --- | --- | --- | --- | --- | --- |
| ***Collinsia* ecotype (18 sweep SHDRs)** | | | | | | | | | | |
| SHDR_005 | CAKOGL010000003: 9.69–9.92 | 9.6 | Leek Springs, Midpines, Mineral King | 6 | none | – | – | – | – | – |
| SHDR_010 | CAKOGL010000004: 10.70–11.36 | 13.1 | Leek Springs, Midpines, Mineral King, Tamarack | 13 | LOCUS1946 | peroxidase isoform X1 | Pxd | 17.8 | 8 | eggshell hardening [Dmel; 9] |
| SHDR_019 | CAKOGL010000005: 13.67–13.88 | 8.0 | Leek Springs, Midpines | 16 | LOCUS2969 | cytochrome P450 monooxygenase | CYP306A1 | 46.6 | 21 | ecdysone synthesis [Lep; 6] |
| SHDR_024 | CAKOGL010000006: 10.29–11.03 | 8.3 | Glacier Lodge, Leek Springs, Tamarack | 28 | LOCUS3652 | protein unc-13 homolog C-like | unc-13 | 42.9 | 0 | synaptic transmission [Dmel; 16] |
| SHDR_026 | CAKOGL010000007: 10.08–10.33 | 8.2 | Leek Springs, Midpines, Mineral King | 14 | LOCUS4371 | kinesin-like protein Klp68D isoform X1 | Klp68D | 0.0 | 21 | axonal transport [Dmel; 11] |
| SHDR_063 | CAKOGL010000011: 22.58–23.68 | 11.7 | Leek Springs, Tamarack | 33 | LOCUS8215 | nephrin | nephrin | 113.6 | 3 | nephrocyte filtration [Dmel; 10] |
| SHDR_074 | CAKOGL010000013: 14.35–14.56 | 7.6 | Leek Springs, Tamarack | 14 | LOCUS9639 | uncharacterized protein LOC123663741 | gustatory receptor | 0.0 | 7 | sugar taste receptor [Lep; 7, 8] |
| SHDR_081 | CAKOGL010000015: 4.86–4.99 | 6.9 | Leek Springs, Midpines, Mineral King, Tamarack | 4 | LOCUS10631 | 7tm_7 | gustatory receptor | 30.3 | 0 | taste receptor [Lep; 8] |
| SHDR_082 | CAKOGL010000015: 10.90–10.98 | 6.7 | Leek Springs, Rabbit Meadow, Tamarack | 5 | LOCUS10870 | putative transcription factor capicua isoform X1 | capicua | 0.0 | 23 | growth, RTK signalling [Dmel; 13] |
| SHDR_083 | CAKOGL010000015: 13.80–13.96 | 11.1 | Leek Springs, Midpines, Tamarack | 7 | LOCUS10959 | gustatory receptor for sugar taste 43a-like | gustatory receptor | 14.2 | 20 | sugar taste receptor [Lep; 7, 8] |
| SHDR_111 | CAKOGL010000028: 8.09–8.29 | 8.1 | Midpines, Mineral King, Tamarack | 7 | LOCUS19708 | leucine-rich melanocyte differentiation-associated protein | LRMDA | 36.3 | 3 | – |
| SHDR_116 | CAKOGL010000029: 0.72–0.94 | 10.5 | Leek Springs, Midpines, Mineral King | 15 | LOCUS20175 | cytochrome P450 9a20 | CYP9 | 6.7 | 6 | xenobiotic oxidation [Lep; 1, 2] |
| SHDR_119 | CAKOGL010000029: 15.70–15.83 | 6.7 | Leek Springs, Tamarack | 4 | LOCUS20687 | ecdysone oxidase-like | ecdysone oxidase | 3.8 | 5 | ecdysone inactivation [Lep; 12] |

| | | | | | | | | | | |
|---|---|---|---|---|---|---|---|---|---|---|
| SHDR_130 | CAKOGL010000030: 21.12–21.40 | 7.6 | Leek Springs, Midpines | 15 | LOCUS 21738 | cytochrome P450 4d2-like | CYP4 | 12.8 | 5 | lipid, hormone oxidation [insects; 5] |
| SHDR_131 | CAKOGL010000030: 21.67–21.86 | 6.5 | Leek Springs, Midpines, Mineral King, Tamarack | 32 | LOCUS 21788 | cytochrome P450 6B2 | CYP6B | 0.0 | 4 | xenobiotic oxidation [Lep; 3, 4] |
| SHDR_132 | CAKOGL010000031: 4.88–4.97 | 8.0 | Glacier Lodge, Leek Springs, Tamarack | 2 | LOCUS 22002 | cytochrome P450 CYP4M9 | CYP4 | 2.1 | 5 | lipid, hormone oxidation [insects; 5] |
| SHDR_136 | CAKOGL010000031: 7.88–8.10 | 6.2 | Leek Springs, Rabbit Meadow, Tamarack | 10 | LOCUS 22127 | glutamate receptor U1 | ionotropic receptor | 0.0 | 12 | chemoreception [Dmel; 14] |
| SHDR_140 | CAKOGL010000031: 19.43–19.57 | 5.0 | Midpines, Mineral King | 6 | LOCUS 22538 | putative fatty acyl-CoA reductase CG5065 isoform X1 | fatty acyl-CoA reductase | 4.5 | 9 | pheromone synthesis [Lep; 15] |
| ***Pedicularis* ecotype (18 sweep SHDRs)** | | | | | | | | | | |
| SHDR_006 | CAKOGL010000003: 12.70–12.98 | 10.5 | Glacier Lodge, Piute, Rabbit Meadow | 6 | LOCUS 1345 | pancreatic lipase-related protein 2 | pancreatic lipase | 50.1 | 6 | lipid digestion [Lep; 21] |
| SHDR_027 | CAKOGL010000008: 13.65–13.79 | 6.6 | Glacier Lodge, Piute, Rabbit Meadow | 9 | LOCUS 5742 | 3-hydroxy-3-methylglutaryl-CoA synthase | HMG-CoA synthase | 1.9 | 8 | juvenile hormone synthesis [insects; 25] |
| SHDR_029 | CAKOGL010000009: 2.35–2.47 | 5.3 | Pinnacles, Rabbit Meadow | 6 | LOCUS 6053 | chymotrypsin-2 | serine protease | 0.0 | 8 | digestion [insects; 17] |
| SHDR_044 | CAKOGL010000011: 6.32–6.44 | 6.8 | Glacier Lodge, Rabbit Meadow | 5 | LOCUS 7602 | carboxypeptidase Q | carboxypeptidase Q | 29.5 | 3 | – |
| SHDR_046 | CAKOGL010000011: 13.25–13.40 | 5.8 | Glacier Lodge, Rabbit Meadow | 7 | LOCUS 7867 | eye-specific diacylglycerol kinase isoform X1 | rdgA | 15.3 | 22 | phototransduction [Dmel; 19] |
| SHDR_047 | CAKOGL010000011: 13.42–13.66 | 7.3 | Glacier Lodge, Rabbit Meadow | 9 | LOCUS 7872 | eye-specific diacylglycerol kinase isoform X1 | rdgA | 35.9 | 22 | phototransduction [Dmel; 19] |
| SHDR_066 | CAKOGL010000013: 3.64–4.58 | 11.5 | Glacier Lodge, Piute, Rabbit Meadow | 38 | LOCUS 9171 | p270 | FAS | 0.0 | 22 | fatty acid synthesis [Dmel; 20] |
| SHDR_070 | CAKOGL010000013: 8.43–8.79 | 6.7 | Glacier Lodge, Rabbit Meadow | 34 | LOCUS 9377 | oxysterol-binding protein 1 isoform X1 | OSBP | 21.9 | 15 | sterol transport [Dmel; 24] |
| SHDR_076 | CAKOGL010000015: 0.05–0.54 | 6.9 | Piute, Rabbit Meadow | 20 | LOCUS 10472 | trypsin, alkaline C | serine protease | 91.3 | 5 | digestion [insects; 17] |
| SHDR_089 | CAKOGL010000017: 10.30–10.43 | 5.5 | Glacier Lodge, Rabbit Meadow | 5 | none | – | – | – | – | – |
| SHDR_092 | CAKOGL010000018: 4.39–4.52 | 9.3 | Pinnacles, Piute, Rabbit Meadow | 4 | LOCUS 12685 | transient receptor potential channel pyrexia isoform X1 | TRP pyrexia | 2.8 | 16 | heat-gated channel [Dmel; 18] |
| SHDR_100 | CAKOGL010000022: 8.91–9.17 | 5.9 | Glacier Lodge, Rabbit Meadow | 12 | LOCUS 14649 | inter-alpha-trypsin inhibitor heavy chain H4 isoform X1 | ITIH4 | 26.7 | 0 | – |
| SHDR_108 | CAKOGL010000025: 6.45–6.77 | 6.6 | Glacier Lodge, Rabbit Meadow | 11 | LOCUS 16871 | trypsin, alkaline A | serine protease | 11.8 | 4 | digestion [insects; 17] |

| | | | | | | | | | | |
|---|---|---|---|---|---|---|---|---|---|---|
| SHDR_122 | CAKOGL010000030: 0.12–0.31 | 7.1 | Glacier Lodge, Rabbit Meadow | 4 | LOCUS 20953 | pickpocket protein 28 | pickpocket | 31.5 | 10 | water taste [Dmel; 23] |
| SHDR_124 | CAKOGL010000030: 7.89–8.19 | 9.7 | Glacier Lodge, Rabbit Meadow | 8 | LOCUS 21247 | elongation of very long chain fatty acids protein AAEL008004 isoform X1 | fatty acid elongase | 31.7 | 10 | cuticle hydrocarbons [insects; 22] |
| SHDR_133 | CAKOGL010000031: 5.06–5.22 | 7.8 | Glacier Lodge, Rabbit Meadow | 4 | LOCUS 22011 | ATP-binding cassette transporter subfamily G member Bm3 isoform X1 | ABCG transporter | 33.2 | 5 | lipid, xenobiotic transport [insects; 26] |
| SHDR_138 | CAKOGL010000031: 8.34–8.47 | 6.2 | Piute, Rabbit Meadow, Tamarack | 9 | LOCUS 22143 | acyl-CoA desaturase | fatty acid desaturase | 10.0 | 25 | pheromone synthesis [Lep; 15, 22] |
| SHDR_139 | CAKOGL010000031: 13.73–13.87 | 5.2 | Glacier Lodge, Leek Springs, Rabbit Meadow | 2 | LOCUS 22382 | ATP-binding cassette sub-family G member 1 isoform X1 | ABCG transporter | 13.4 | 9 | lipid, xenobiotic transport [insects; 26] |

**Table S4. GO terms enriched among the focal genes of sweep SHDRs.** All terms with parentchild p < 0.01 (topGO, Fisher's exact test), for each ecotype. Ont., ontology (BP, biological process; MF, molecular function; CC, cellular component); Annotated, background genes (of 12,215) carrying the term; SHDRs, SHDRs whose focal gene carries the term; Expected, expected number of focal genes; p, parentchild p; FDR, Benjamini–Hochberg FDR within ecotype and ontology; Merged p, parentchild p after merging the adjacent sweep SHDRs SHDR_046/047 and SHDR_130/131; Robust, the term still has p < 0.01 after merging (terms shown in Figure 5).

| GO ID | GO term | Ont. | Annotated | SHDRs | Expected | p | FDR | Merged p | Robust | Focal genes (SHDR) |
|---|---|---|---|---|---|---|---|---|---|---|
| ***Collinsia* ecotype (11 terms; 10 robust to merging)** | | | | | | | | | | |
| GO:0046906 | tetrapyrrole binding | MF | 202 | 6 | 0.26 | $1.5 \times 10^{-7}$ | $2.0 \times 10^{-4}$ | $3.1 \times 10^{-6}$ | yes | Pxd (SHDR_010), CYP306A1 (SHDR_019), CYP9 (SHDR_116), CYP4 (SHDR_130), CYP6B (SHDR_131), CYP4 (SHDR_132) |
| GO:0016491 | oxidoreductase activity | MF | 839 | 8 | 1.06 | $6.3 \times 10^{-6}$ | 0.004 | $3.2 \times 10^{-5}$ | yes | Pxd (SHDR_010), CYP306A1 (SHDR_019), CYP9 (SHDR_116), ecdysone oxidase (SHDR_119), CYP4 (SHDR_130), CYP6B (SHDR_131), CYP4 (SHDR_132), fatty acyl-CoA reductase (SHDR_140) |
| GO:0005506 | iron ion binding | MF | 206 | 5 | 0.26 | $4.3 \times 10^{-4}$ | 0.19 | 0.0020 | yes | CYP306A1 (SHDR_019), CYP9 (SHDR_116), CYP4 (SHDR_130), CYP6B (SHDR_131), CYP4 (SHDR_132) |
| GO:0042180 | ketone metabolic process | BP | 113 | 2 | 0.12 | 0.0015 | 1 | 0.0015 | yes | CYP306A1 (SHDR_019), ecdysone oxidase (SHDR_119) |
| GO:0042445 | hormone metabolic process | BP | 204 | 2 | 0.22 | 0.0050 | 1 | 0.0050 | yes | CYP306A1 (SHDR_019), ecdysone oxidase (SHDR_119) |
| GO:0005783 | endoplasmic reticulum | CC | 842 | 4 | 0.98 | 0.0058 | 1 | 0.0058 | yes | CYP306A1 (SHDR_019), CYP9 (SHDR_116), CYP4 (SHDR_130), CYP4 (SHDR_132) |
| GO:0045229 | external encapsulating structure organization | BP | 187 | 2 | 0.20 | 0.0075 | 1 | 0.0075 | yes | Pxd (SHDR_010), capicua (SHDR_082) |
| GO:0031984 | organelle subcompartment | CC | 735 | 4 | 0.86 | 0.0084 | 1 | 0.0084 | yes | CYP306A1 (SHDR_019), CYP9 (SHDR_116), CYP4 (SHDR_130), CYP4 (SHDR_132) |
| GO:0032989 | cellular anatomical entity morphogenesis | BP | 199 | 2 | 0.22 | 0.0085 | 1 | 0.0085 | yes | Pxd (SHDR_010), capicua (SHDR_082) |
| GO:0006629 | lipid metabolic process | BP | 858 | 3 | 0.94 | 0.0092 | 1 | 0.0092 | yes | CYP306A1 (SHDR_019), ecdysone oxidase (SHDR_119), fatty acyl-CoA reductase (SHDR_140) |
| GO:0004497 | monooxygenase activity | MF | 162 | 5 | 0.21 | 0.0086 | 1 | 0.029 | no | CYP306A1 (SHDR_019), CYP9 (SHDR_116), CYP4 (SHDR_130), CYP6B (SHDR_131), CYP4 (SHDR_132) |
| ***Pedicularis* ecotype (15 terms; 5 robust to merging)** | | | | | | | | | | |

| | | | | | | | | | | |
|---|---|---|---|---|---|---|---|---|---|---|
| GO:0008610 | lipid biosynthetic process | BP | 366 | 6 | 0.53 | $1.4 \times 10^{-5}$ | 0.064 | $1.2 \times 10^{-4}$ | yes | HMG-CoA synthase (SHDR_027), rdgA (SHDR_046), rdgA (SHDR_047), FAS (SHDR_066), fatty acid elongase (SHDR_124), fatty acid desaturase (SHDR_138) |
| GO:0006629 | lipid metabolic process | BP | 858 | 8 | 1.25 | $3.6 \times 10^{-5}$ | 0.082 | $1.8 \times 10^{-4}$ | yes | pancreatic lipase (SHDR_006), HMG-CoA synthase (SHDR_027), rdgA (SHDR_046), rdgA (SHDR_047), FAS (SHDR_066), fatty acid elongase (SHDR_124), fatty acid desaturase (SHDR_138), ABCG transporter (SHDR_139) |
| GO:0104004 | cellular response to environmental stimulus | BP | 101 | 3 | 0.15 | $1.8 \times 10^{-4}$ | 0.21 | 0.0039 | yes | rdgA (SHDR_046), rdgA (SHDR_047), pickpocket (SHDR_122) |
| GO:0044283 | small molecule biosynthetic process | BP | 343 | 4 | 0.50 | $8.1 \times 10^{-4}$ | 0.62 | $3.7 \times 10^{-4}$ | yes | HMG-CoA synthase (SHDR_027), FAS (SHDR_066), fatty acid elongase (SHDR_124), fatty acid desaturase (SHDR_138) |
| GO:0003824 | catalytic activity | MF | 4814 | 13 | 6.96 | 0.0024 | 1 | 0.0045 | yes | pancreatic lipase (SHDR_006), HMG-CoA synthase (SHDR_027), serine protease (SHDR_029), carboxypeptidase Q (SHDR_044), rdgA (SHDR_046), rdgA (SHDR_047), FAS (SHDR_066), serine protease (SHDR_076), serine protease (SHDR_108), fatty acid elongase (SHDR_124), ABCG transporter (SHDR_133), fatty acid desaturase (SHDR_138), ABCG transporter (SHDR_139) |
| GO:0046834 | lipid phosphorylation | BP | 6 | 2 | 0.01 | $1.2 \times 10^{-4}$ | 0.18 | 0.012 | no | rdgA (SHDR_046), rdgA (SHDR_047) |
| GO:0004143 | ATP-dependent diacylglycerol kinase activity | MF | 8 | 2 | 0.01 | $3.6 \times 10^{-4}$ | 0.48 | 0.020 | no | rdgA (SHDR_046), rdgA (SHDR_047) |
| GO:0045494 | photoreceptor cell maintenance | BP | 25 | 2 | 0.04 | $3.8 \times 10^{-4}$ | 0.34 | 0.025 | no | rdgA (SHDR_046), rdgA (SHDR_047) |
| GO:0007602 | phototransduction | BP | 87 | 2 | 0.13 | 0.0016 | 0.91 | 0.040 | no | rdgA (SHDR_046), rdgA (SHDR_047) |
| GO:0008277 | regulation of G protein-coupled receptor signaling pathway | BP | 56 | 2 | 0.08 | 0.0016 | 0.91 | 0.041 | no | rdgA (SHDR_046), rdgA (SHDR_047) |
| GO:0001727 | lipid kinase activity | MF | 20 | 2 | 0.03 | 0.0017 | 1 | 0.043 | no | rdgA (SHDR_046), rdgA (SHDR_047) |
| GO:0045744 | negative regulation of G protein-coupled receptor signaling pathway | BP | 38 | 2 | 0.06 | 0.0020 | 0.91 | 0.045 | no | rdgA (SHDR_046), rdgA (SHDR_047) |
| GO:0006638 | neutral lipid metabolic process | BP | 68 | 4 | 0.10 | 0.0020 | 0.91 | 0.013 | no | rdgA (SHDR_046), rdgA (SHDR_047), FAS (SHDR_066), ABCG transporter (SHDR_139) |

| | | | | | | | | | | |
|---|---|---|---|---|---|---|---|---|---|---|
| GO:0022400 | regulation of opsin-mediated signaling pathway | BP | 29 | 2 | 0.04 | 0.0050 | 1 | 0.072 | no | rdgA (SHDR_046), rdgA (SHDR_047) |
| GO:0009628 | response to abiotic stimulus | BP | 532 | 4 | 0.78 | 0.0099 | 1 | 0.041 | no | rdgA (SHDR_046), rdgA (SHDR_047), TRP pyrexia (SHDR_092), pickpocket (SHDR_122) |

**Table S5. The nine Euphydryas editha populations analysed, ordered by ecotype and host plant species (blue, Collinsia-feeding; yellow, Pedicularis-feeding).** n, number of individuals retained after quality control and used for the FST, dXY, diversity and sweep analyses; Collection years, years in which the analysed individuals were collected; Latitude and Longitude, mean over the collection sites of the analysed individuals (one to three sites per population); Mean sequencing depth (range), mean across individuals of each individual's median autosomal window depth (mosdepth, mapping quality ≥ 20), with the lowest and highest individual values in parentheses.

| Population | Ecotype | Host plant | n | Collection years | Latitude (°N) | Longitude (°W) | Mean sequencing depth (range) |
| --- | --- | --- | --- | --- | --- | --- | --- |
| Leek Springs | *Collinsia* | *Collinsia torreyi* | 25 | 2024, 2025 | 38.6723 | 120.2982 | 6.8 (2.4–11.2) |
| Tamarack | *Collinsia* | *Collinsia torreyi* | 25 | 2022, 2024 | 37.2290 | 119.1767 | 8.2 (3.0–11.6) |
| Midpines | *Collinsia* | *Collinsia tinctoria* | 23 | 2025 | 37.5304 | 119.9251 | 7.2 (5.9–9.2) |
| Mineral King | *Collinsia* | *Collinsia tinctoria* | 8 | 2024, 2025 | 36.4479 | 118.7736 | 6.8 (2.6–9.5) |
| Rabbit Meadow | *Pedicularis* | *Pedicularis semibarbata* | 25 | 2022, 2024 | 36.7123 | 118.8673 | 12.0 (11.2–13.0) |
| Piute | *Pedicularis* | *Pedicularis semibarbata* | 25 | 2022, 2024 | 35.4553 | 118.3841 | 8.7 (6.6–13.8) |
| Glacier Lodge Road | *Pedicularis* | *Pedicularis semibarbata* | 8 | 2025 | 37.1227 | 118.4393 | 5.3 (4.0–7.5) |
| Pinnacles | *Pedicularis* | *Pedicularis densiflora* | 7 | 2025 | 36.4718 | 121.1885 | 4.9 (1.6–7.8) |
| Del Puerto Canyon | *Pedicularis* | *Pedicularis densiflora* | 5 | 2025 | 37.4065 | 121.4110 | 7.0 (6.1–8.0) |
| **Total** | | | **151** | | | | **8.1 (1.6–13.8)** |

**Note S1.** Nutritional quality of Collinsia torreyi and Pedicularis semibarbata

To compare nutritional quality between *C. torreyi* and *P. semibarbata*, we measured nitrogen (N) and carbon (C) content in field-collected plants using elemental analysis. Plants were collected from Tamarack Ridge, Piute Mountain and Rabbit Meadow, with each sample (*C. torreyi*: $n = 7$, *P. semibarbata*: $n = 11$) consisting of approximately 50 *Pedicularis* and 100 *Collinsia* plants. After being dipped briefly in ethanol (30 seconds) for a separate surface-compound analysis, plants were dried at 60 °C to constant weight, and ground to a fine powder with a mortar and pestle. Three technical replicates (circa 4 mg) per sample were analysed on a Costech 4010 elemental analyser at 1010 °C with sulphanilamide (Elemental microanalysis, circa 0.01 - 4.5 mg) as calibration and soil standard (Elemental microanalysis, circa 1 - 10 mg) as control.

Differences in nutritional quality were tested with linear mixed-effects models (LMMs) using the *glmmTMB* package (Brooks *et al.* 2017). N and C content (% of dry weight) as well as C:N ratios were the response variables, and species (*C. torreyi* and *P. semibarbata*) the explanatory variable. Sample ID was included as a random effect. Model diagnostics, assessed with the *DHARMa* package (Hartig 2026), indicated heteroscedasticity between species for N and C:N. Species-specific dispersion (dispformula = ~ Species) was therefore included in those models.

We found that *C. torreyi* and *P. semibarbata* differed in all measured aspects of nutritional quality (Fig. S13). Specifically, *P. semibarbata* had higher nitrogen (mean ± SE: 3.88 ± 0.16 % vs. 1.34 ± 0.20 %, $z = 10.14$, $p < 0.001$) and carbon (44.40 ± 0.14 % vs. 43.10 ± 0.17 %, $z = 5.87$, $p < 0.001$) content as well as a lower C:N ratio (11.80 ± 1.28 vs. 33.60 ± 1.61, $z = -10.63$, $p < 0.001$) compared to *C. torreyi*.
